# NICHESv2: edge-level ligand-receptor communication analysis with deterministic scoring and flexible neighborhood aggregation

**DOI:** 10.64898/2026.12.02.770588

**Authors:** Nuoya Wang, Diego S. P. Aracena, Sophie E. Edelstein, William Dorst, Katarina H. Lile, Maria Tomas Graciá, Naoya Kitamura, Shuozhen Bao, Aaron Osgood-Zimmerman, Christopher Kuo, Micha Sam Brickman Raredon

**Affiliations:** Department of Anesthesiology, Yale School of Medicine, New Haven, CT, USA; Vascular Biology and Therapeutics Program, Yale School of Medicine, New Haven, CT, USA; Yale School of Medicine, New Haven, CT, USA; Program in Translational Biomedicine (PTB), Yale School of Medicine, New Haven, CT, USA; Department of Thoracic Surgery, Faculty of Medicine, University of Toyama, Toyama, Japan; Department of Biomedical Engineering, Yale University, New Haven, CT, USA; OZ Labs LLC, State College, PA, USA; Department of Pediatrics, Keck School of Medicine, University of Southern California, Los Angeles, CA, USA; Cancer and Blood Disease Institute, Division of Hematology-Oncology, Children’s Hospital Los Angeles, Los Angeles, CA, USA; Yale Biomedical Imaging Institute, Yale University, New Haven, CT, USA; Human and Translational Immunology Program, Yale University, New Haven, CT, USA

**Keywords:** Cell-cell communication, Ligand-receptor interactions, Spatial transcriptomics, Single-cell RNA sequencing, Tissue microenvironment, Cellular niche, Lung regeneration, R package

## Abstract

Cell-to-cell communication can be inferred from ligand-receptor expression in single-cell and spatial transcriptomics. However, most tools aggregate at cellular/cell-type level or report statistical significance rather than signal magnitude. We present NICHESv2, a redesign of NICHES (NICHESv1) that scores communication deterministically at cell-cell pair resolution, using a sparse model that scales to tissue atlas size. Its aggregation framework decomposes each cell’s neighborhood into five directional categories while sender and receiver identities are preserved. NICHESv2 exports to TissuePlex for interactive tissue-embedded visualization. Applied to a post-pneumonectomy lung regeneration atlas (∼330,000 cells), NICHESv2 resolves and characterizes microenvironmental remodeling, including a regeneration-emergent transitional-epithelial niche.

## Background

Cell-to-cell communication (CCC) mediated by ligand-receptor (LR) interactions plays an important role in tissue development, homeostasis and response to diseases [1, 2]. Inferring these interactions computationally from transcriptomic data has emerged as a central goal of single-cell biology, enabling reconstruction of intercellular signaling networks from gene expression measurements alone [3]. The rapid development of spatial transcriptomics technologies, including sequencing-based platforms such as Visium and imaging-based methods such as Xenium, MERFISH, and seqFISH, now allows routine resolution of gene expression across hundreds of thousands of cells with preserved spatial coordinates [4–10]. This spatial context transforms CCC from a statistical association problem into a physically grounded one, where proximity constrains which specific cell-to-cell interactions are biologically plausible.

Numerous computational methods have been developed for inferring CCC, but many share two limitations that constrain analysis (Table 1). First, most of the methods, including CellChat [11], CellPhoneDB [12], NATMI [13], and LIANA+ [14], aggregate expression across annotated cell populations and report communication at the cell-type level, discarding the identity of individual sending and receiving cells. Second, many methods frame communication as a question of statistical specificity, deriving significance by permuting cell-type labels. Such tests ask whether an interaction is specific to a cell-type pair, rather than how strong it is, and can potentially penalize biologically real interactions that are shared across many cell types [15]. These limitations motivated a smaller class of methods that score LR interactions deterministically at cell-cell pair resolution; NICHES [16], referred to hereafter as NICHESv1, was an early example. A step-by-step protocol for applying NICHESv1 to imaging-based spatial data has since been published [17]. We refer to each directed pair of cells as an edge, and to each ligand paired with its receptor as a ligand-receptor mechanism (LRM). These two are independent axes: edges are defined by cell identity and proximity alone, and each edge will be scored for every LRM.

**Table 1.** Comparison of cell-cell communication tools across key methodological dimensions.

| **Tool** | **Input data** | **Computation resolution** | **Aggregation** | **Score philosophy** | **Edge table** | **Spatial visualization** | **Ref.** |
|---|---|---|---|---|---|---|---|
| *This work* |  |  |  |  |  |  |  |
| *NICHESv2* | Both | Cell pair – LRM | Cell pair – LRM; neighborhood (five categories); cell type | Magnitude | ✓ | Tissue-embedded edges (TissuePlex) |  |
| *NICHESv1* | Both | Cell pair – LRM | Cell pair; cell (send / receive); neighborhood (incoming/outgoing only) | Magnitude | ✓ | — | [16] |
| *Cell-pair computation, cell-pair output* |  |  |  |  |  |  |  |
| *Scriabin* | scRNA | Cell pair – LRM | Cell pair – LRM; gene programs | Magnitude | ✓ | — | [23] |
| *COMMOT* | Spatial | Cell pair – LRM | Cell pair – LRM (transport matrix); cell (directional) | Magnitude | ✓ | Vector field | [18] |
| *DeepTalk* | Spatial | Cell pair – LRM | Cell pair – LRM (adjacent only) | Probabilistic + permutation | ✗ | Spatial scatter | [19] |
| *Spacia* | Spatial | Cell pair – LRM | Cell pair – LRM (top pairs) | Probabilistic | ✗ | Selected arrows | [20] |
| *Cell-pair computation, coarser output* |  |  |  |  |  |  |  |
| *CytoSignal* | Spatial | Cell pair – LRM | Cell (receiver only) | Magnitude + permutation | ✗ | Spatial scatter | [22] |
| *spaCI* | Spatial | Cell pair – LRM | Cell type | Probabilistic | ✗ | Chord diagram | [21] |
| *Cell-type level* |  |  |  |  |  |  |  |
| *CellChat / v2* | Both | Cell type | Cell type | Magnitude + permutation | ✗ | Abstract network | [11] |
| *LIANA+* | Both | Cell type; spot (spatial) | Cell type | Meta-framework | ✗ | Abstract network | [14] |
| *CellPhoneDB* | scRNA | Cell type | Cell type | Permutation | ✗ | — | [12] |
| *SingleCellSignalR* | scRNA | Cell type | Cell type | Magnitude | ✗ | — | [15] |
| *ICELLNET* | scRNA | Cell type | Cell type | Magnitude | ✗ | — | [26] |
| *NATMI* | scRNA | Cell type | Cell type | Magnitude | ✗ | — | [13] |
| *Connectome* | scRNA | Cell type | Cell type | Magnitude | ✗ | — | [27] |
| *stLearn* | Spatial | Cell type | Cell type | Permutation | ✗ | Spatial heatmap | [28] |
| *SpatialDM* | Spatial | LR pair (tissue-wide) | Global / local spots | Permutation | ✗ | Spatial heatmap | [29] |

Recently, more methods have joined NICHESv1 in computing CCC at cell-cell pair resolution in single-cell and spatial data, including COMMOT [18], DeepTalk [19], Spacia [20], spaCI [21], CytoSignal [22], and Scriabin [23]. However, three gaps remain in this class. First, most of them collapse the full edge-LRM signal to cell-type summaries, per-cell composites, or selected high-confidence pairs before output, so that individual edges cannot be queried downstream. Second, none of them summarize a cell’s whole spatial neighborhood while keeping the contributing edges identifiable; NICHESv1 aggregates only the incoming and outgoing edges and blends them into a single value. Keeping every edge of the neighborhood, not only the incoming and outgoing ones, is important because cells with similar summed scores can sit in different neighborhoods, and only the edges show which cells contribute to each score. Third, pairwise scoring at atlas scale remains computationally demanding: NICHESv1 computes a dense edge-LRM matrix whose memory footprint precludes tissue-atlas analysis.

Here we present NICHESv2, a complete redesign of NICHESv1 that addresses these gaps. We use a sparse long-format data model to store only non-zero pairwise scores, so that memory and runtime scale with interaction density rather than with the full edge-LRM matrix. With this deterministic, complete edge-level output, communication can be rendered as a tissue-embedded edge graph, which can be interactively analyzed by a companion visualization tool TissuePlex [24] at tissue-atlas scale. NICHESv2 also introduces a neighborhood aggregation framework that sorts edges around a focal cell into five directional categories: incoming, outgoing, cross-neighborhood, self-autocrine, and other-autocrine. Each edge is traceable to its sender and receiver, which to our knowledge no earlier method achieves across a cell’s entire neighborhood. NICHESv2 further decouples the input expression matrix from the downstream scoring function: any non-negative gene-by-cell matrix, such as raw counts or log-normalized expression, can be paired with a user-selected scoring function. NICHESv2 allows the user to choose between spatial k-nearest-neighbor (kNN), spatial radius, and non-spatial edge construction through a single framework-independent interface. Contemporary multi-species LR databases are available directly through the tool offline, and multi-sample datasets can be run natively with parallel processing.

To demonstrate the utility of NICHESv2, we have analyzed a post-pneumonectomy lung regeneration (PPLR) atlas [25] of approximately 330,000 cells and compared the results with those from other existing tools. Our analyses revealed that 1) the choice of input expression matrix (raw vs. log-normalized) reorganizes communication topology at the spatial edge level while leaving atlas-wide interaction totals nearly unchanged; 2) for a given LRM, most individual cells only send or only receive, and many cell types mainly send through some LRM families and mainly receive through others; 3) a cell’s microenvironment is dominated by signals exchanged between its neighbors rather than those sent or received by itself, so including these signals describes the microenvironment more completely; and 4) neighborhood composition resolves a regeneration-emergent transitional-epithelial niche.

### Aggregation

*Neighborhood (five categories)*: per-cell summaries of incoming, outgoing, cross-neighborhood, self-autocrine and other-autocrine signals across all LRM pairs. *Neighborhood (incoming/outgoing only)*: per-cell summaries of the edges the focal cell sends or receives, blended into a single value. *Cell (send / receive)*: per-cell aggregation of signals sent or received, across the neighborhood (spatial) or full dataset (non-spatial). *Cell (receiver only)*: score assigned to the receiving cell; contributing senders are collapsed into a single weighted composite, with no per-sender score retained. *Cell (directional)*: per-cell net signaling direction derived from the transport matrix.

### Score philosophy

*Magnitude*: deterministic score with no null model (product of ligand and receptor expression, or an optimal-transport-derived quantity). *Permutation*: significance from a null built by shuffling either cell-type labels (tests specificity) or spatial coordinates (tests spatial structure). *Probabilistic*: posterior probability or learned score from a Bayesian or machine-learning model. *Meta-framework*: aggregates results from multiple existing methods.

### Edge table

Whether a complete, queryable sender–receiver–LRM–score table is available as primary output. ✓ yes; ✗ no.

### Spatial visualization

*Tissue-embedded edges (TissuePlex)*: each sender–receiver pair rendered as a line segment at true tissue coordinates, filterable per LRM. *Vector field*: per-cell directional arrows summarizing net signaling flow.

## Results

### Overview of NICHESv2

NICHESv2 takes a gene-by-cell expression matrix, per-cell metadata, and an LR database, builds a directed edge list, scores every LRM on every edge, and stores the result in the NICHESObject, a 15-slot S3 class that organizes LR communication data across four levels: cell, edge, neighborhood, and gene/LRM (Fig. 1). Function, argument, object and file names are set in monospace type throughout. Rather than materializing a dense edge-LRM score matrix, NICHESv2 stores only non-zero scores in sparse long-format data tables, so memory scales with observed interaction density (Methods). Expression can be supplied as a raw sparse matrix, a Seurat V4 or V5 object, or an AnnData (.h5ad) file, and LR pairs are drawn from bundled offline databases or any user-supplied data frame. We demonstrate NICHESv2 throughout on a post-pneumonectomy lung regeneration (PPLR) atlas [25]: 330,317 cells profiled by Xenium spatial transcriptomics in 24 rat lung sections, taken at homeostasis (Day 0) and during inflammation (Day 3), regeneration (Day 7) and maturation (Day 14) after pneumonectomy, from three animals per timepoint and two anatomical regions (adventitial and subpleural) each (Methods).

**Figure 1.**
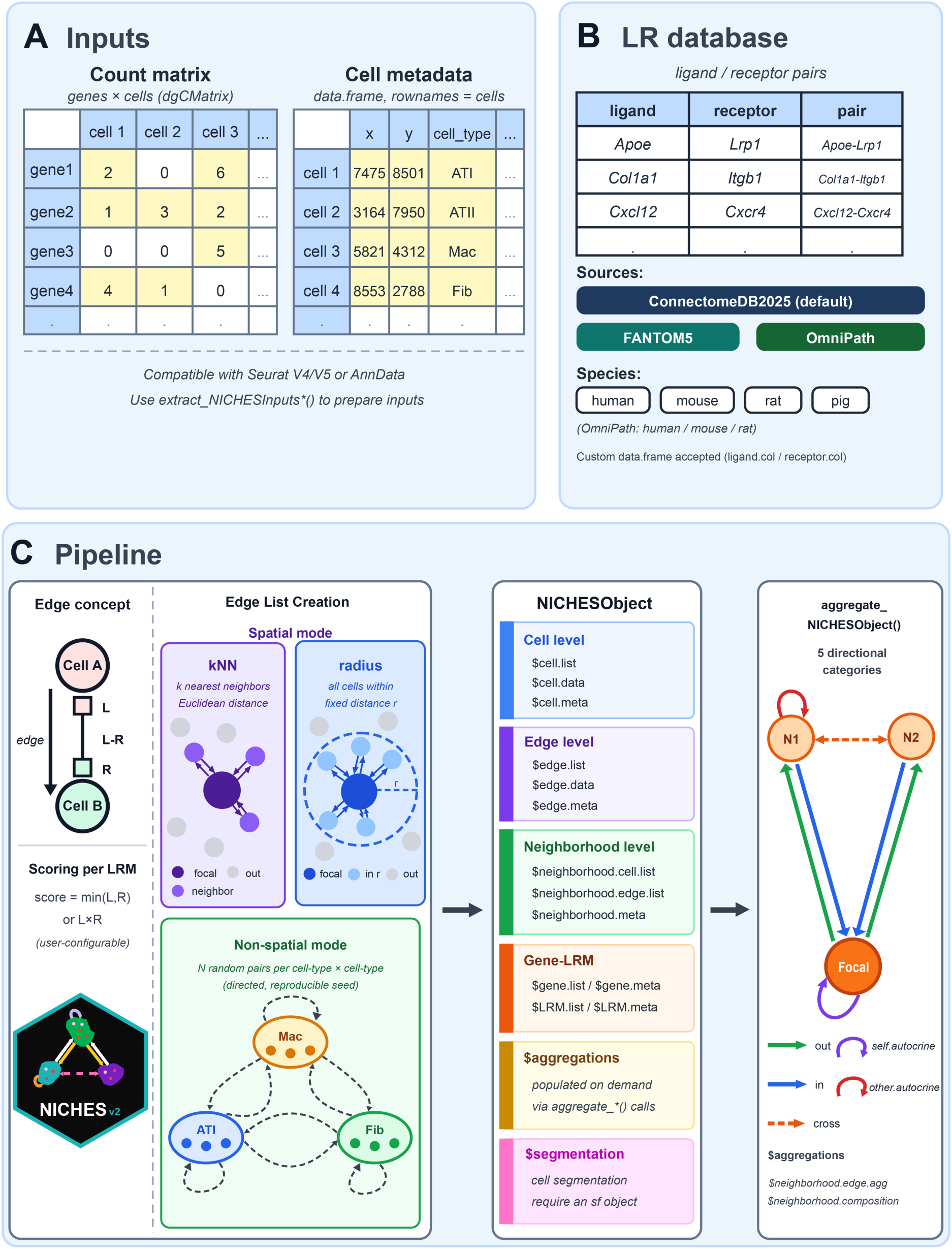
Overview of NICHESv2 inputs, ligand-receptor database, and workflow. (A) Inputs: a gene-cell count matrix (raw or normalized counts; dgCMatrix) and a per-cell metadata table carrying spatial coordinates (x, y) and optional cell-type labels; inputs may be supplied directly or extracted from Seurat V4/V5 or AnnData objects. (B) LR database: pairs are drawn from ConnectomeDB2025 (default: human, mouse, rat, pig), FANTOM5 (human, mouse, rat, pig), OmniPath (human, mouse, rat), or a user-supplied data frame. (C) Workflow. Each directed edge links a sending cell’s ligand to a receiving cell’s receptor and is scored per LRM by the product or minimum of the two expression values (zero-preserving and user-configurable). Edge lists are built in spatial mode by k-nearest-neighbor or fixed-radius search, or in non-spatial mode by type-stratified random pairing. Scores populate the 15-slot NICHESObject, organized into cell, edge, neighborhood, and gene/LRM levels, with optional segmentation and an $aggregations list filled on demand. aggregate_NICHESObject() decomposes each focal cell’s neighborhood into five directional edge categories: incoming (in), outgoing (out), cross-neighborhood (cross), self-autocrine, and other-autocrine. Per-cell directional summaries are stored in $aggregations$neighborhood.edge.agg and neighborhood cell-type composition in $aggregations$neighborhood.composition. The NICHESv2 logo (bottom left of C) depicts the five directional edge categories shown in (C).

### Computational efficiency at scale

To compare the two tools fairly, we configured NICHESv2 and NICHESv1 to produce identical output, directed pairwise LR scores for every neighbor pair within 25 µm, and varied dataset size from 5,065 to 158,690 cells by cropping the PPLR atlas (Methods). At the largest size both tools completed, NICHESv2 on four cores finished in 241 seconds against 2,242 seconds for NICHESv1, a 9.3-fold speed-up (Fig. 2A). On a single core, NICHESv2 remained 4.3-fold faster and used 83 GB of peak memory against 690 GB for NICHESv1, an 8.3-fold reduction (Fig. 2B). NICHESv1 could not run beyond 158,690 cells on our high-performance computing (HPC) node due to memory restriction.

**Figure 2.**
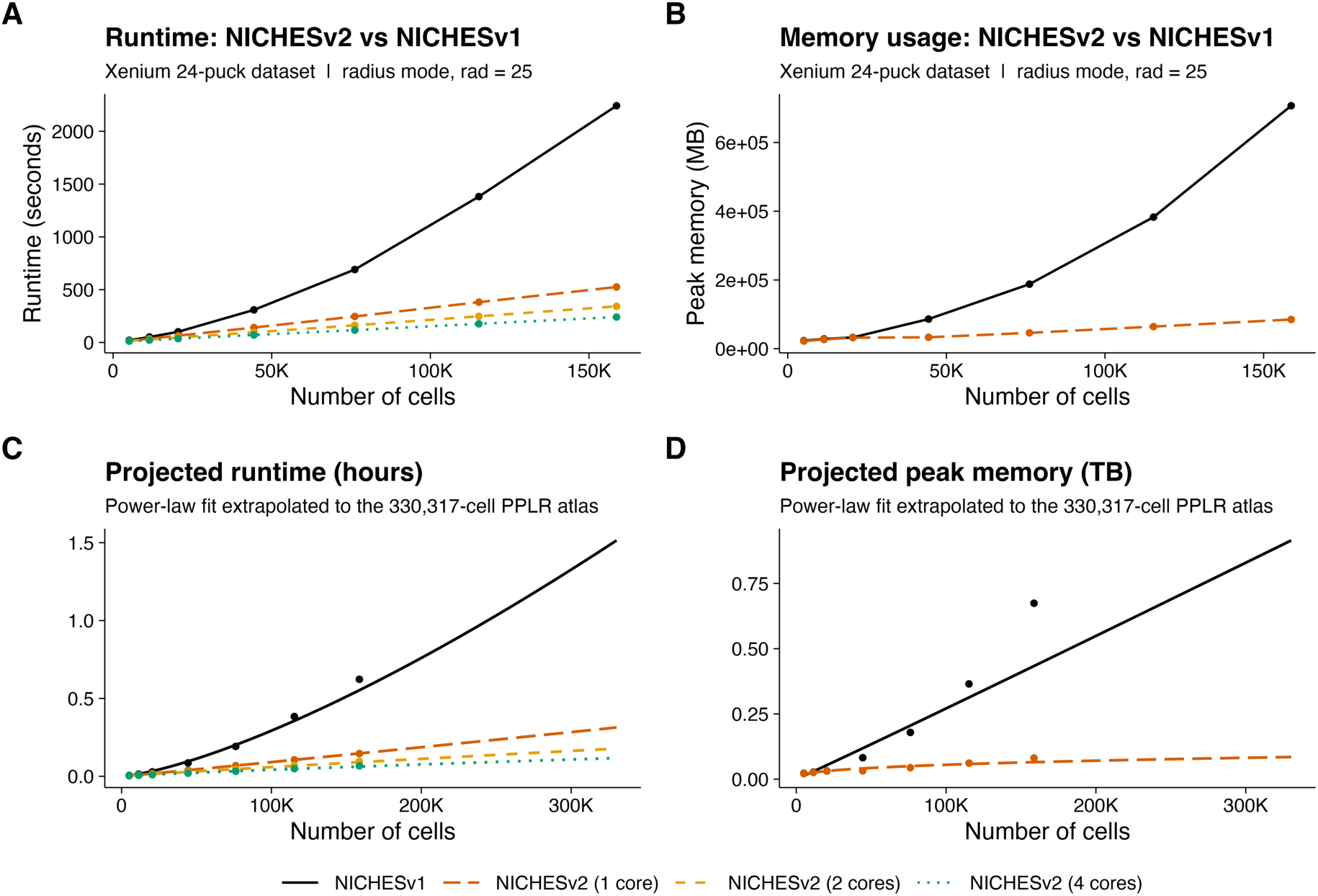
Computational efficiency of NICHESv2 versus NICHESv1 on the PPLR atlas (Methods). (A) Wall-clock runtime against dataset size for NICHESv2 at n.cores = 1, 2, and 4 versus NICHESv1 and (B) peak memory for NICHESv2 at n.cores = 1 versus NICHESv1; lines connect measured points. (C, D) Power-law fits to the seven measured sizes, projected to the full PPLR atlas size (330,317 cells) for (C) runtime, in hours, and (D) peak memory, in terabytes; points are measured values and curves the fitted scaling. Projections illustrate the scaling trend rather than predict exact values.

Power-law fits to the seven measured sizes separate the two tools cleanly, with runtime growing as n^1.4 for NICHESv1 against n^1.0 for NICHESv2, and peak memory as n^1.0 against n^0.4, with NICHESv2 on one core (Fig. 2C, D). Extrapolated to the full atlas of 330,317 cells, NICHESv1 would need roughly 1.5 hours and 0.9 TB of memory, approaching the ∼1 TB capacity of our node, against about 19 minutes on one core (7 minutes on four) and 87 GB for NICHESv2; even the steeper fit to the four largest sizes projects only 138 GB (Methods). The complete atlas is therefore routine for NICHESv2 and effectively out of reach for NICHESv1.

Two design choices account for the difference. To find neighbors, NICHESv2 runs a single kd-tree fixed-radius search (dbscan::frNN) and returns only the pairs within range, whereas NICHESv1 builds a full cell-by-cell distance matrix and a matching adjacency matrix before extracting edges; at 158,690 cells each of those matrices alone occupies roughly 190 GB. NICHESv2 then stores scores in a sparse long-format data.table keyed on (edge, LRM), keeping only non-zero entries, while NICHESv1 materializes a dense edge-LRM matrix regardless of sparsity. The quadratic cost of the first step and the dense storage of the second together produce both the runtime and memory gap.

### Scoring settings reshape edge-level signal

In addition to improvement in efficiency, NICHESv2 also differs significantly from NICHESv1 in terms of scoring settings in CCC. A per-edge LR score is the result of two independent choices: which input expression matrix to score, and how to combine the sending ligand and receiving receptor into a single number (the scoring function). NICHESv1 applied a single pre-determined scoring function, the product, to log-normalized expression from the Seurat data layer (NICHESv1 also accepts matrix inputs, so users may extract the raw expression manually if they want). NICHESv2 separates the option, defining a two-by-two design space of four scoring settings. Below, we describe each axis in turn, then show that the choice of scoring setting reshapes communication at the resolution NICHESv2 targets.

The first choice is the input expression matrix. Raw counts record how many transcripts of each gene a cell carries, so raw scores grow with the transcript counts of both the sending and the receiving cell. Log-normalization instead divides each gene’s count by its cell’s total transcripts before scaling and log-transforming, so it measures expression relative to the cell’s total. A ligand or receptor detected at a low level can therefore still score highly if it is a large proportion of that cell’s transcripts (Fig. 3B). Neither is universally correct, and how the choice changes which edges score highest depends on the dataset. We examine the impact of this choice below.

**Figure 3.**
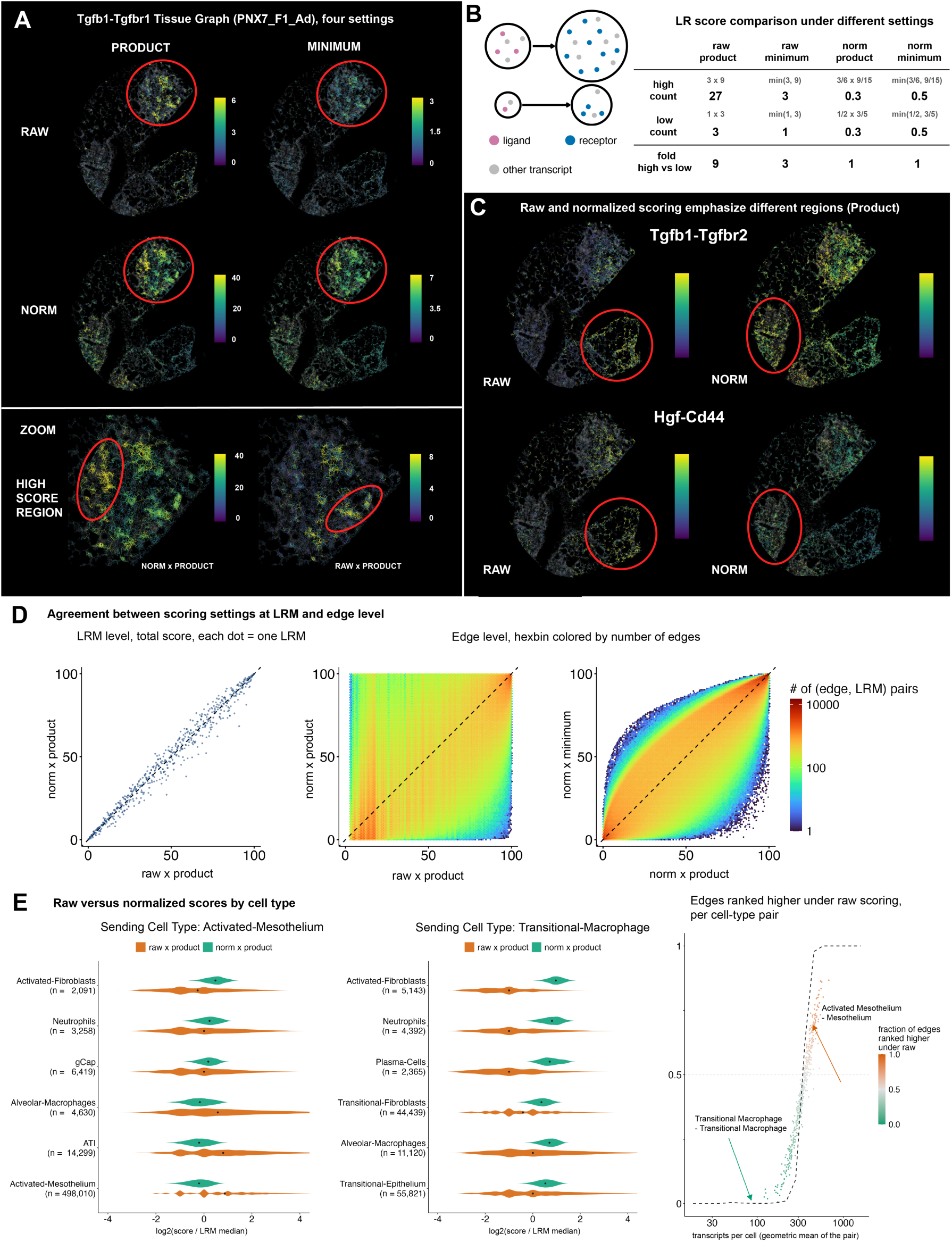
Scoring settings reshape edge-level signal in the PPLR atlas. (A) *Tgfb1-Tgfbr1* in one Day-7 adventitial section (PNX7_F1_Ad), rendered in situ with TissuePlex. Edges are colored by score. Top two rows, the same LRM under the four settings, each with its own score scale. Bottom row, the high-score region magnified, with red ellipses marking the brightest edges. Scale bars, 500 µm (top two rows) and 200 µm (bottom row). (B) Two sender-receiver pairs with equal ligand and receptor proportions but different transcript counts. Each table cell shows its calculation above the score. Normalization is drawn as a simple proportion, and the log-normalization used here depends only on that proportion. (C) *Tgfb1-Tgfbr2* and *Hgf-Cd44* in the same section under product scoring, as in (A). Red ellipses mark the region each setting emphasizes. Scale bars, 500 µm. (D) Left, one point per LRM (n = 558), placed by the percentile of its total score among all LRMs under each setting. Middle, the same for edges, each scored as a percentile within its LRM. Right, normalized-product against normalized-minimum scoring, as in the middle panel. Edge panels, 4.3 million (edge, LRM) pairs from a fixed 150,000-edge sample (Methods), shown as hexagons colored by count. Points on the dashed line rank identically under both settings. (E) Left and middle, for two sending cell types, scores of their edges to the six receiving cell types that shift most between raw-product and normalized-product scoring, relative to the LRM’s median. Points mark medians. Right, each dot is one sender-receiver cell-type pair (Vector Type), placed by the geometric-mean transcript count of its two cell types (x) and the fraction of its edges ranked higher under raw than under normalized scoring (y). Dashed line, binned trend across all pairs. Arrows mark one pair for each sending cell type shown at left and middle.

The second choice is the scoring function, which combines the sending cell’s ligand expression and the receiving cell’s receptor expression into a single score. NICHESv2 currently provides two scoring options, the product and the minimum. The product multiplies ligand expression by receptor expression, so a high value of one can compensate for a low value of the other. The minimum takes the smaller of the two expression values, so the lower-expressed gene sets the score and no such compensation occurs. Both functions are zero-preserving and differ only in how they treat imbalance between ligand and receptor expression. Many other functions are possible: the geometric mean used by Scriabin, which ranks edges identically to the product; saturating functions based on the law of mass action, as in CellChat; or functions that also weight each edge by the distance between its two cells. Any function that returns zero when either ligand or receptor expression is absent would fit this framework.

To see how these choices play out in tissue, we scored a single LRM, *Tgfb1-Tgfbr1*, in one representative Day-7 adventitial section (PNX7_F1_Ad) under all four settings and rendered the tissue graph with TissuePlex (Fig. 3A). We found that all four settings highlighted the same spatially coherent signaling niche, though on very different score scales (Fig. 3A, top). Within that niche, however, normalized and raw scoring emphasized different cells: their highest-scoring edges fell in separate regions of the niche (Fig. 3A, bottom).

To test whether this was specific to one LRM, we screened all 558 LRMs in the same section for those whose edge rankings differed most between raw and normalized scoring (Methods), and show two of them, *Tgfb1-Tgfbr2* and *Hgf-Cd44*, as examples. Both showed the same pattern (Fig. 3C). Normalized scoring emphasized a region rich in transitional macrophages, whose cells carry few transcripts, while raw scoring emphasized a region rich in alveolar type II (ATII) cells, which carry many (Additional file 1: Fig. S1).

At the LRM level, where each LRM was summarized by its total score over all edges, all four settings ranked the LRMs almost identically (Spearman ρ ≥ 0.98; Fig. 3D, left). At the edge level, comparing how two settings ranked the edges within each LRM, agreement was much weaker when the input expression matrix changed (median ρ = 0.47 for raw-product versus normalized-product scoring) and stronger when only the scoring function changed (Fig. 3D, middle and right; Methods). This implies that analyses based on aggregated scores may miss differences between settings that appear only at edge resolution.

In the PPLR dataset, the edge-level difference between raw and normalized scoring followed the number of transcripts per cell, which reflects both biological and technical differences between cells. Within each LRM, transcript count, measured either as transcripts or as detected genes per cell, was associated with about half of the variance in normalized scores, which were higher for edges between low-count cells, but with less than a tenth of the variance in raw scores (Additional file 1: Fig. S2). The same pattern appeared among cell types. For a low-count sending population (transitional macrophages), normalized scoring placed its edges above the LRM median score for nearly all receiving cell types. For a high-count one (activated mesothelium), raw scoring gave higher scores to its edges with high-count receiving cell types, and normalized scoring to those with low-count receiving cell types (Fig. 3E, left and middle). Across all sender-receiver cell-type pairs (Vector Types), the fraction of a pair’s edges ranked higher by score under raw than under normalized scoring rose with the pair’s transcript count (Fig. 3E, right). Cell type did not change this beyond its transcript count. Within each of the 470 cell-type pairs, the more transcripts an edge’s two cells carried, the higher the edge was ranked under raw relative to normalized scoring (Additional file 1: Fig. S2C, D).

### Cell-pair-resolution tools agree on LRM totals but differ in what their outputs preserve

As shown above, the edge-level resolution of NICHESv2 identifies which cell sends a signal to which and quantifies the strength of that signal. Several other tools also compute CCC at this resolution, each with its own strengths and limitations, so we benchmarked NICHESv2 against them.

We first compared NICHESv2 with CytoSignal and COMMOT, two spatial tools that compute signaling between individual cells, on one PPLR section (PNX7_F1_Ad). For each LRM, each tool scores how much signal every cell receives. Summing these per-cell scores over the section gave a total score for each LRM, and the Spearman correlation of these total scores across LRMs was 0.95 to 0.98 for every pair of tools. At the single-cell level, we took one LRM at a time and computed the Spearman correlation between two tools’ per-cell scores across cells, giving one correlation value per LRM (Fig. 4A shows the distribution). The median of these correlations was 0.37 between NICHESv2 and CytoSignal and 0.17 between NICHESv2 and COMMOT (Methods). CytoSignal and COMMOT agreed with each other no better (median 0.39; Additional file 1: Fig. S3). The three tools therefore agreed on the total score of each LRM in a section, but not on which cells received it, so next we compared them on what their outputs preserve.

**Figure 4.**
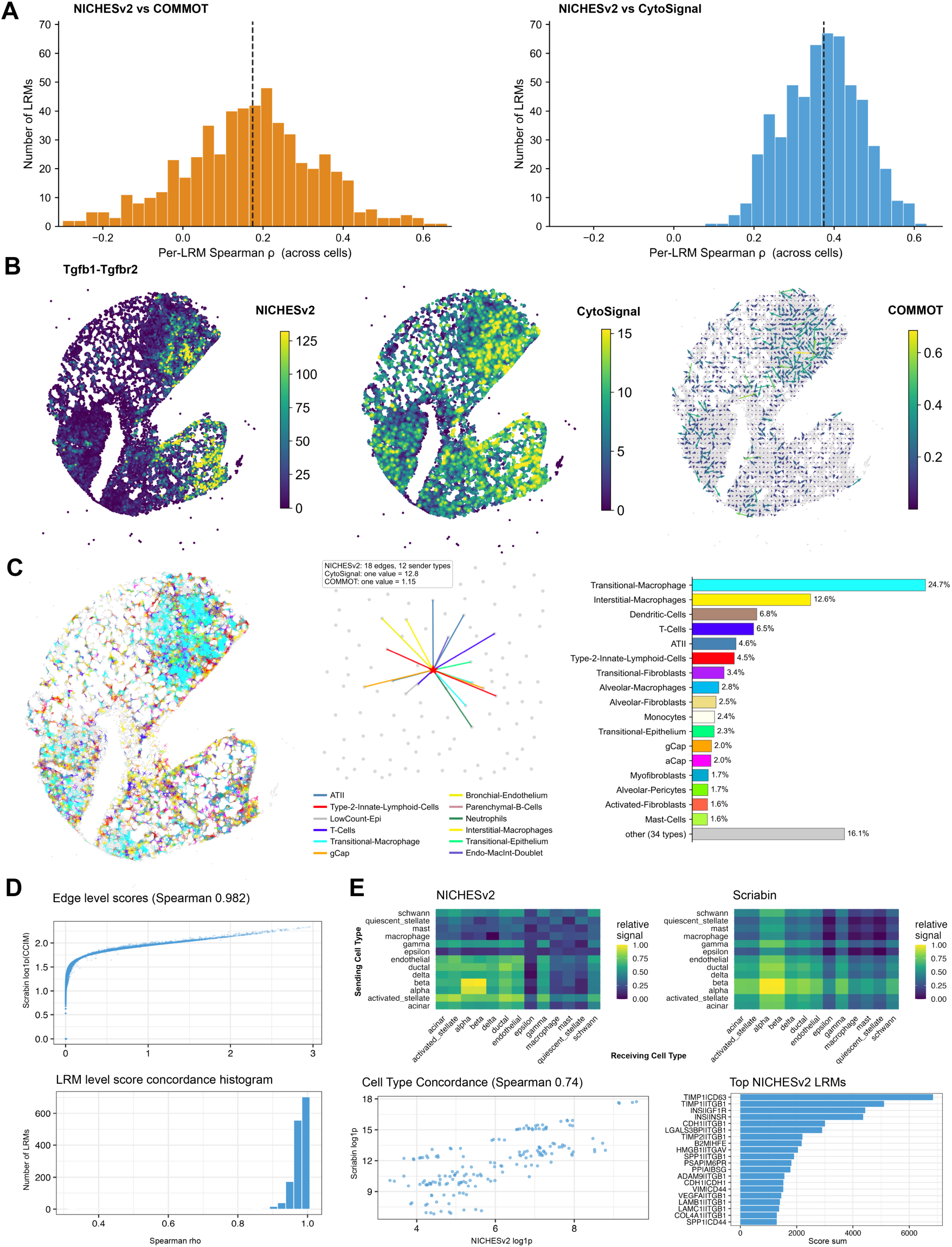
Benchmarking NICHESv2 against cell-pair-resolution communication tools. (A) Agreement at the single-cell level in PPLR section PNX7_F1_Ad, between NICHESv2 and COMMOT (left) and between NICHESv2 and CytoSignal (right). Histograms show, over LRMs, the Spearman correlation between the two tools’ per-cell scores across cells, one correlation per LRM. Dashed lines, medians (0.17 and 0.37). The same comparison between CytoSignal and COMMOT, which excludes NICHESv2, is shown in Additional file 1: Fig. S3. (B) One LRM (*Tgfb1-Tgfbr2*, same section) in each tool’s native output form. NICHESv2 and CytoSignal give one score per receiving cell, the sum of its incoming edge scores for NICHESv2 and its LRscore for CytoSignal, with unscored cells shown as 0. COMMOT is shown as its receiver vector field. (C) NICHESv2 preserves the sender. Left, every directed sender-receiver edge drawn at its spatial coordinates and colored by sending cell type. Center, the incoming *Tgfb1-Tgfbr2* signal of one focal receiver resolved into 18 edges from twelve sender types, where CytoSignal’s output and COMMOT’s receiver summary each give a single value. Right, each sending cell type’s share of all 64,063 edges, with types below 1.6% pooled. (D) Non-spatial comparison with Scriabin on the panc8 fluidigmc1 pancreatic islet dataset [30] (638 cells), each tool run with its recommended normalization (Methods). Top, per-edge scores under the two tools (Spearman 0.982). Bottom, distribution of per-LRM Spearman correlations across edges, for LRMs with at least 30 edges. (E) Cell-type communication from the same edges. Top, total signal for each sending (y) and receiving (x) cell-type pair under each tool, log-transformed and scaled from 0 to 1 within each tool. Bottom left, the two tools’ totals for each cell-type pair (Spearman 0.74). Bottom right, the 20 LRMs with the highest total NICHESv2 score, which include known islet signals such as *INS-INSR* and *INS-IGF1R*.

Rendered *in situ* for a representative interaction (*Tgfb1-Tgfbr2*, section PNX7_F1_Ad), all three tools localized the signal to the same tissue territories but differed in how they computed it and in the form of their output (Fig. 4B). CytoSignal gives each receiving cell one score per LRM, formed by adding up ligand from all nearby cells with weights that fall off with distance, so the score cannot be split back into contributions from individual senders. It also imputes receptor expression from neighboring cells before scoring, so cells that do not express the receptor can still receive a score. COMMOT does score every sender-receiver pair, but through optimal transport, in which nearby cells compete for the same ligand, so a pair’s score changes with the cells around it. Its tissue-level view summarizes these scores as per-cell totals and a flow field.

NICHESv2 keeps every scored edge for each LRM at its spatial coordinates, and because each score depends only on the sending and receiving cells, a receiver’s incoming signal can be traced back to its senders. Drawn across the section and colored by sending cell type, the 64,063 *Tgfb1-Tgfbr2* edges show both where each signal originates and where it arrives (Fig. 4C, left). For one focal cell, its incoming *Tgfb1-Tgfbr2* signal resolved into edges from twelve sender cell types, which CytoSignal’s output and COMMOT’s per-cell summary report as a single number (Fig. 4C, center). Because each edge keeps its sender, edges can also be grouped by sending cell type. Across the section, transitional and interstitial macrophages together sent 37% of the *Tgfb1-Tgfbr2* edges (Fig. 4C, right).

Because Scriabin preserves all edges but is not spatial, we compared it with NICHESv2 separately, on a non-spatial pancreatic islet dataset [30]. Scriabin scores each edge by the geometric mean of ligand and receptor expression, which orders edges exactly as the product used by NICHESv2 does, so on identical input the two tools would agree perfectly. To compare them as they are actually used, we ran each tool with its recommended normalization, SCTransform for Scriabin and log-normalization for NICHESv2. The Spearman correlation of edge scores between the two tools was 0.98 (Fig. 4D), and that of the summed signal for each sender-receiver cell-type pair was 0.74 (Fig. 4E). Thus, among the tools compared here, NICHESv2 is the only one whose edge scores are retained in full, determined only by the two cells they connect, and placed at their spatial coordinates. This allows analysis of which cell communicates with which, through which mechanism, and in which local neighborhood.

### Aggregated edges agree with CellChat and resolve communication per cell and per neighborhood

Having compared NICHESv2 with other edge-level tools, we next compared it with cell-type-level tools, using the widely used CellChat as the reference. We ran CellChat in spatial mode on the PPLR atlas, with the same single-gene ligand-receptor pairs and a matching 25 µm range, and for each LRM summarized each cell type’s total strength as a sender and as a receiver in both tools. The two tools ranked cell types consistently, with a median per-LRM Spearman correlation of 0.87 for senders (378 LRMs) and 0.84 for receivers (439 LRMs; Fig. 5A, left; Methods). For *Hgf-Met*, both NICHESv2 and CellChat identified alveolar fibroblasts and alveolar pericytes as the strongest senders to ATII cells (Fig. 5A, right). Five more LRMs, with high to low agreement between the two tools, are shown in Additional file 1: Fig. S4. NICHESv2 is therefore consistent with CellChat at the cell-type level, while retaining every edge beneath that summary.

**Figure 5.**
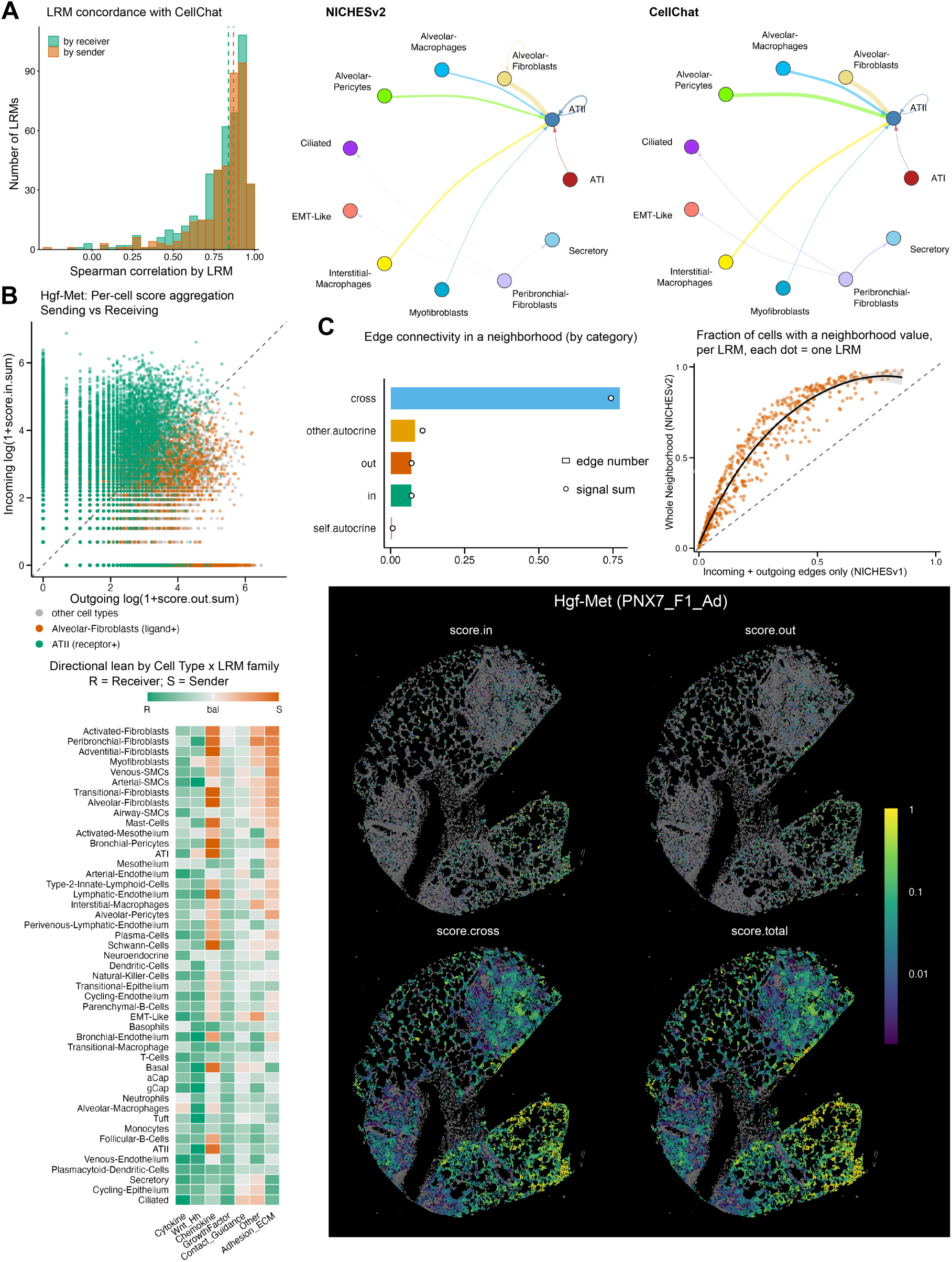
Aggregated edges agree with CellChat and resolve communication per cell and per neighborhood. (A) Comparison with CellChat by sending and receiving cell type. Left, per-LRM Spearman correlation between the two tools across cell types, by sender (378 LRMs) and by receiver (439 LRMs). Dashed lines, medians (0.87 and 0.84). Right, the strongest *Hgf-Met* channels between cell types in each tool, with edge width scaled to that tool’s strongest channel. (B) Sending and receiving resolved per cell. Top, outgoing versus incoming *Hgf-Met* score of each cell, shown as ln(1 + summed edge score), with alveolar fibroblasts (ligand-expressing) and ATII cells (receptor-expressing) highlighted. Bottom, mean send/receive polarity of each cell type (rows) for each LRM family (columns, Additional file 2: Table S1), from receive only (green) to send only (orange), color scale capped at 0.25 and 0.75. Because some families are received by more cells than send them, whole columns can lean one way. (C) Neighborhood aggregation in five edge categories. Top left, share of all neighborhood edges with a non-zero score (bars) and of their summed score (circles) in each category across the atlas. Top right, for each LRM (n = 558), the fraction of cells whose neighborhood contains an edge with a non-zero score, counting incoming and outgoing edges only (x, the aggregation available in NICHESv1) or adding cross-neighborhood edges (y). Points cannot fall below the dashed y = x line. Solid line, loess fit. Bottom, *Hgf-Met* in section PNX7_F1_Ad, with each cell colored by the summed score of its incoming, outgoing, cross-neighborhood or all neighborhood edges, divided by the total number of edges in its neighborhood. The four maps share one logarithmic color scale spanning the 1st to 99th percentile of non-zero total scores (0.0014 to 1.03). Cells with a score of zero are gray.

Because every edge is retained, NICHESv2 can measure how much each cell sends and receives, rather than only how much each cell type does. We found that most cells either only sent or only received a given signal. Across the atlas, in 79% of the cell-LRM pairs with any signal, the cell only sent or only received that LRM (Methods; Additional file 1: Fig. S5). *Hgf-Met* is a typical example (Fig. 5B, top). Each point is one cell, placed by the summed score of its outgoing *Hgf-Met* edges (x) and of its incoming edges (y). Cells on the x-axis only sent, cells on the y-axis only received, and cells between the axes did both. Most alveolar fibroblasts only sent and most ATII cells only received, so the direction between these two cell types in Fig. 5A also held for the individual cells within them.

Since most cells acted either as senders or as receivers for a given LRM, rarely as both, we asked whether the cells of one type tend to send or to receive consistently across LRM families, or whether this changes from one family to another. We grouped the LRMs into families by the molecular family of their ligand (Additional file 2: Table S1). For each cell and each LRM for which the cell had a non-zero outgoing or incoming score, we divided its outgoing score by the sum of the two. We call this value the send/receive polarity. It is 1 when the cell only sent through that LRM and 0 when it only received, and so represents the direction of the cell’s signaling for that LRM. Each block of the heatmap in Fig. 5B (bottom) corresponds to one cell type and one LRM family, and is colored by the average polarity over all of its cell-LRM pairs (Methods). The color thus shows whether that cell type leaned toward sending (orange) or receiving (green) through the LRMs of that family. For 28 of the 47 cell types, the average polarity was above 0.55 in at least one LRM family and below 0.45 in at least one other, so these cell types leaned toward sending some specific signals and toward receiving others. ATII cells, for example, leaned toward sending chemokines, mainly *Cxcl12*, but toward receiving Wnt signals. Both agree with earlier work showing that ATII cells secrete CXCL12 after injury [31] and that ATII stem cells are maintained by Wnt from neighboring fibroblasts [32].

A cell’s microenvironment is not limited to the signals it sends or receives itself. Secreted ligands spread over tens of micrometers, so the signals a cell is exposed to also depend on what its neighbors exchange with one another [33], and spatial studies describe tissue microenvironments by whole cellular neighborhoods [34]. NICHESv2 therefore splits edges in a focal cell’s neighborhood into one of five categories: incoming and outgoing edges have the focal cell as receiver or sender; cross-neighborhood edges connect two of its neighbors without involving the focal cell; self-autocrine edges are the focal cell signaling to itself, and other-autocrine edges are a neighbor signaling to itself.

Most edges in a neighborhood connect two neighbors rather than a neighbor and the focal cell, which follows from geometry. With a median of 15 neighbors per cell at 25 µm, cross-neighborhood edges made up 80% of all neighborhood edges. Edges with a non-zero score followed the same split, with cross-neighborhood edges accounting for 77% of them and 74% of the summed score (Fig. 5C, top left). Incoming and outgoing edges, the only ones NICHESv1 aggregates, made up 14%, so aggregating them alone misses most of a neighborhood’s signal. For each LRM, we counted the cells whose neighborhood contained at least one edge with a non-zero score for that LRM, once using incoming and outgoing edges only and once adding cross-neighborhood edges. Across the 558 LRMs, the median share of such cells was 21% with incoming and outgoing edges only and 52% with cross-neighborhood edges added (Fig. 5C, top right).

To see how these categories are distributed in tissue, we mapped *Hgf-Met* in section PNX7_F1_Ad (Fig. 5C, bottom). Each cell is colored by the summed score of one category of its neighborhood edges (incoming, outgoing, cross-neighborhood, or all five categories together as the total), divided by the total number of edges in its neighborhood (Methods). Cells with a score of zero are gray. Fewer than a quarter of cells had a non-zero incoming or outgoing score, whereas more than three quarters had a non-zero total score, mostly from cross-neighborhood edges.

### Neighborhood composition reveals a transitional niche that forms during lung regeneration

Because NICHESv2 builds neighborhoods from spatial coordinates, it also records which cell types sit next to each other, independently of any LR signal. How cell types are arranged in a tissue is informative in its own right, and spatial studies have used the cell-type composition of neighborhoods to define tissue microenvironments [34]. For each cell, NICHESv2 counts the neighbors of each cell type and divides each count by the total number of cells in the neighborhood, giving the fraction of the neighborhood made up by each type (Methods). We applied this analysis to the PPLR atlas to follow how the lung was reorganized during regeneration. Averaging these fractions over all cells of one type gave a composition matrix, in which each row is a focal cell type, each column is a neighbor cell type, and each entry is the average fraction of that neighbor type around cells of the focal type. Fig. 6A shows how this matrix changed from homeostasis (Day 0) to regeneration (Day 7). The strongest change spanning a whole column was in interstitial macrophages, which became more common neighbors of every cell type. Their share of all cells also rose, from 1.9% at Day 0 to 7.2% at Day 7, so this column reflects macrophages spreading through the regenerating tissue rather than gathering around particular cell types. This agrees with work in mice showing that monocytes recruited to the lung after pneumonectomy, and the macrophages derived from them, promote regeneration [35].

**Figure 6.**
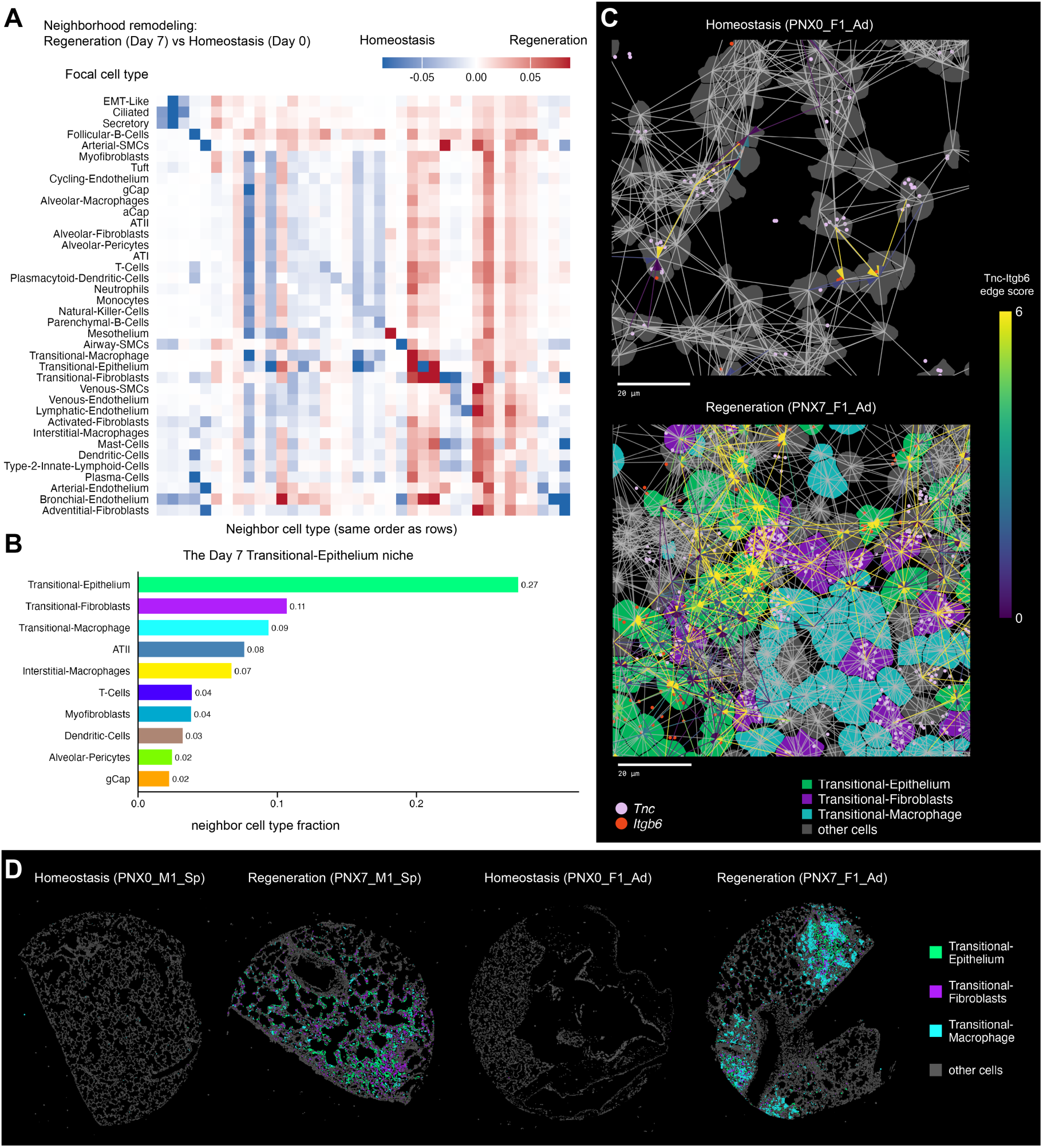
Neighborhood composition reveals a transitional niche that forms during lung regeneration. (A) Change in neighborhood composition from homeostasis (Day 0) to regeneration (Day 7). Rows are focal cell types and columns are neighbor cell types, in the same order as the rows. Each entry is the Day-7 minus Day-0 difference in the average fraction of that neighbor type among the neighbors of the focal type (red, more common at Day 7, and blue, more common at Day 0), with the color scale capped at ±0.086. Rows and columns are ordered by hierarchical clustering. Cell types with fewer than 30 cells at either timepoint are not shown, except the three transitional types (38 of 44 types shown, Methods). (B) The ten most common neighbor types of transitional epithelial cells at Day 7 (n = 2,143), as the average fraction of their neighbors, with each cell counted among its own neighbors. Doublet and low-count annotations are not shown. (C) *Tnc-Itgb6* signaling at homeostasis (top, PNX0_F1_Ad) and regeneration (bottom, PNX7_F1_Ad), rendered in TissuePlex at the same scale. Segmented cells are colored by cell type, and dots mark *Tnc* and *Itgb6* transcripts. Colored arrows are *Tnc-Itgb6* edges, pointing from the sending to the receiving cell and colored by raw-product edge score on a color scale fixed at 0 to 6 in both views. Gray lines are the other edges between these cells. Scale bars, 20 µm. (D) The three transitional cell types in whole subpleural (Sp) and adventitial (Ad) sections at homeostasis and regeneration, with all other cells in gray. All four maps are drawn at the same scale.

Beyond the aforementioned broader changes in neighborhood composition, a distinct pattern was identified among transitional epithelial, fibroblast, and macrophage populations (Fig. 6A). Transitional epithelial states arise after lung injury in mice [36–38], and in the PPLR atlas transitional epithelial cells were likewise nearly absent at homeostasis (3 of 77,397 cells) and made up 2.6% of cells at Day 7. By Day 7, each of the three transitional types became a more common neighbor of the other two, indicating that they co-localized. The neighbors of Day-7 transitional epithelial cells confirmed this (Fig. 6B). Besides other transitional epithelial cells, their most common neighbors were transitional fibroblasts and transitional macrophages, which together made up 20% of their neighbors, 2.4 times their combined share of all Day-7 cells (Methods). In whole sections at Day 7, the three types were found in the same regions, whereas all three were rare at homeostasis (Fig. 6D). In the regenerating rat lung, transitional epithelial cells therefore formed a niche with transitional fibroblasts and macrophages.

Within this niche, NICHESv2 also scored the edges between transitional cells and showed which cells sent and which received each LRM. One example is *Tnc-Itgb6* (Fig. 6C). Tenascin-C, encoded by *Tnc*, is highly expressed in the lung after acute injury [39], and the integrin αvβ6, whose β6 subunit is encoded by *Itgb6*, is largely absent from the normal adult lung but induced in alveolar epithelial cells during injury [40]. At homeostasis, few *Tnc-Itgb6* edges were present. At Day 7, *Tnc-Itgb6* edges were far more numerous, and many were sent by transitional fibroblasts and received by transitional epithelial cells. The niche found by neighborhood composition was therefore also a site of predicted injury-associated signaling, which NICHESv2 resolved down to individual sending and receiving cells.

## Discussion

### Positioning among cell-cell communication tools

The landscape of tools for inferring LR communication has expanded rapidly. Table 1 compares the tools on several features, including the resolution at which scores are computed, the score computation philosophy, and whether a complete edge table survives to the output. Among cell-type-level tools, CellPhoneDB [12] and stLearn [28] derive significance from permuted labels, whereas NATMI [13], Connectome [27], SingleCellSignalR [15] and ICELLNET [26] report deterministic magnitude scores with no null model. Among edge-level tools, spaCI [21], CytoSignal [22], DeepTalk [19] and Spacia [20] compute scores between cell pairs but do not report them in their output. Scriabin [23] exports the complete edge table, but carries no spatial coordinates, and COMMOT [18] returns a sender-by-receiver matrix per interaction whose optimal-transport scores depend on both the surrounding cells and the pair. NICHESv2 applies to both spatial and non-spatial datasets, scores magnitude deterministically and outputs every edge, which can be exported to TissuePlex for interactive viewing.

### Score philosophy: deterministic magnitude versus probabilistic inference

A fundamental divide in LR inference is whether the primary question is “how strong is this signal?” or “is this interaction statistically specific to this cell-type pairing or metadata label?”. Permutation-based frameworks, which shuffle cell-type assignments and recompute scores to build a null distribution, address the latter. This approach is statistically principled when the goal is identifying interactions enriched in a particular cell type or context, but it is not designed to rank signal magnitude across cells or conditions. Interactions present across many cell populations, such as a ligand-receptor pair expressed by most immune cell types, score high in many cell-type combinations. Shuffled combinations then also score high. The observed pairing therefore does not stand out from the null, and the interaction is called non-specific. This is the correct behavior for a test of specificity, but it means that such a test does not report the magnitude of an interaction that is biologically real and quantitatively important [15]. Probabilistic frameworks, including DeepTalk [19], Spacia [20] and spaCI [21], replace the null model with a learned one and report a posterior probability or a network-derived score. The same caveat applies. A high probability that an interaction exists does not measure how much signal it carries.

NICHESv2 targets the magnitude question directly and treats the specificity or probability view as complementary rather than competing. The score at each edge is the product (or minimum) of the sending cell’s ligand expression and the receiving cell’s receptor expression. The result is a deterministic magnitude with no null model required. Specificity can still be tested downstream by permutation. Because every edge keeps its score together with its sender and receiver identities, cell-type labels can be shuffled and the existing edge scores re-aggregated, without rescoring. Given a fixed input expression matrix, scores are directly comparable across cells, timepoints, and conditions. Which input expression matrix is used still matters, because a raw-count score scales with transcript count while a normalized score does not (Fig. 3). NICHESv2 therefore leaves the choice of the input expression matrix and the scoring function to the user.

### Preserving edge resolution from computation to output

Several spatial LR tools compute intermediate scores at the edge level but do not preserve this resolution in their output. For example, spaCI applies a graph attention network whose edge weights are cell-pair-level quantities, but the primary deliverables are binary LR pair detection and cell-type chord diagrams, both of which aggregate away cell identity. CytoSignal weights the ligand expression of neighboring cells by their distance to each receiving cell and combines it into one value. The score for a receiving cell therefore includes all senders at once, and the identity of each sender is lost. COMMOT is an exception. It returns its cell-by-cell transport matrix for every LRM, but because receivers compete for ligand, the same pair of cells can score differently in different tissue contexts. In practice, neither spaCI nor CytoSignal can answer the question “what signal did cell A send to cell B via LRM X, and how does that compare across timepoints?” from its primary output. COMMOT can answer the first part but not the comparison across timepoints, because its answer changes with the surrounding tissue. NICHESv2’s $edge.data table, keyed on (edge, LRM), preserves the answer to this question throughout the entire analysis, from construction through aggregation and export.

### Tissue-embedded visualization of LR communication

A consequence of preserving full cell-pair resolution is that NICHESv2 can export every individual sender-receiver edge, with its true tissue coordinates and per-LRM score, to a .parquet file. The TissuePlex visualization platform renders this as a tissue-embedded communication graph, in which each edge is drawn as a line segment between the centroids of its two cells (Fig. 3A, Fig. 6C). Most cell-type tools output abstract networks and chord diagrams, which arrange nodes algorithmically and carry no tissue geometry. Vector field tools keep the geometry but replace individual edges with a single directional arrow per cell. The TissuePlex representation preserves both the communication information (which cells, which LRM, what magnitude) and the spatial information (the position of each cell) without data reduction, so a user can see where in the tissue a signal is strong, and which cells send and receive it.

### Design philosophy and user-facing choices

NICHESv2 provides several analysis choices to users rather than a single prescribed workflow. The option to define neighborhoods by kNN or by fixed radius accommodates different types of prior knowledge. kNN does not depend on coordinate units, while a physical radius is more interpretable when the coordinates carry a known scale, such as microns in Xenium data. For users unsure of the radius, Explore_Radius_Neighborhood() provides a diagnostic curve relating radius to the expected neighbor count, so the radius can be chosen before the object is built. Similarly, both the product and minimum scoring functions are offered because both are zero-preserving, so an absent ligand or receptor yields zero signal. We have not systematically evaluated which scoring function better reflects true signaling biology across datasets. Such a comparison needs experimental ground truth, for example, from perturbing a ligand or its receptor in tissue (by genetic deletion or blocking antibodies) and measuring whether receptor activation or target-gene induction in receiving cells tracks the product or the minimum score, or from co-culture systems in which ligand- and receptor-expressing cells are mixed at controlled ratios.

The input expression matrix is likewise left to the user. In the same tissue, raw and normalized scoring brought different cell populations forward, and in this dataset the two weighted the number of transcripts per cell in opposite directions (Fig. 3C, E). Transcript count reflects both biology, such as cell size and transcriptional activity, and technical factors, such as detection efficiency and segmentation, so neither is correct in general, and which is more appropriate depends on the data and the biological question. NICHESv2 defaults to raw-count product scoring for convenience and reproducibility, but this default is a starting point rather than a recommendation. The scoring function is set in create_NICHESObject(), and the input expression matrix by the layer passed to the extraction functions (raw counts by default), which report the layer they use. When the populations of interest differ widely in transcript count, comparing both settings is informative, and TissuePlex can display them side by side in the same tissue.

### Limitations

Because no gold standard exists yet for CCC [2, 3], we assessed NICHESv2 by recovery of known biology and agreement with an independent tool (CellChat) rather than against a null benchmark. Four further caveats apply. First, scored signals depend entirely on the chosen LR database. Pairs absent from the database are invisible to the analysis, and database coverage varies considerably across species and tissue compartments. Second, co-expression is a proxy for signaling activity, not a direct measurement. A high score indicates that both partners are transcribed in the relevant cells but does not confirm translation, ligand secretion, receptor binding, or downstream transduction. Third, spatial proximity as defined by spot- or cell-level coordinates is not equivalent to physical membrane contact, particularly in lower-resolution platforms such as Visium where a single spot may capture signal from multiple cells and the spots themselves are placed far apart. Fourth, NICHESv2 reports LR signal as a magnitude rather than a P-value. Statistical questions, such as differential testing of aggregation scores between conditions or spatial autocorrelation of per-cell scores, can be addressed by applying standard methods to the scores within a single input expression matrix (Fig. 3).

### Future directions

NICHESv2’s neighborhood slot architecture is well suited to trajectory-aware analysis. The neighbors of each cell and the edges among them are already stored, so every cell carries its own neighborhood LR profile. Coupling these profiles to RNA velocity vectors or pseudotime trajectories could reveal how signaling changes as cells move along differentiation trajectories.

The per-cell send/receive polarity (Fig. 5B) points to a further use. At present, polarity is an expression-based ratio indicating whether a cell leans toward sending or receiving. However, if sending and receiving were instead defined by biological evidence, such as target-gene induction in receiving cells, the same per-cell, per-LRM scores could map how signaling roles vary across cell states, tissue regions and timepoints. For example, they could test whether ATII cells, which leaned toward sending chemokines and receiving Wnt signals across the atlas, keep these roles during regeneration.

Spatial proteomics could address the second caveat above. Because any non-negative feature-by-cell matrix can be scored, the same framework could be applied to protein measurements, or to paired transcript and protein measurements from the same tissue, to test how well transcript-based scores reflect ligand and receptor protein.

## Conclusions

In this paper, we introduce NICHESv2, a deterministic, edge-level framework for LR communication analysis preserving individual cell-pair identity from scoring through aggregation and interactive visualization. By combining a sparse long-format data model with a five-category neighborhood aggregation framework and a lossless export pathway to TissuePlex, NICHESv2 enables spatial LR analysis at tissue atlas scale while retaining the resolution needed to ask how communication varies between individual cells in the same tissue niche. Applied to the PPLR atlas, NICHESv2 agreed with CellChat at the cell-type level, and showed that scoring settings that rank LRMs almost identically can still rank individual edges differently. The composition of each cell’s spatial neighborhood further revealed that, by Day 7 of regeneration, transitional epithelial cells, which were nearly absent in homeostasis, formed a co-localized niche with transitional fibroblasts and macrophages. The tool is available as an R package [41].

## Methods

### Software implementation and availability

NICHESv2 is implemented as an R package and requires R >= 4.1.0 (R >= 4.2 for the AnnData reader). Core dependencies include data.table for sparse long-format storage and keyed joins, Matrix for sparse matrix arithmetic, RANN for k-nearest-neighbor graph construction, dbscan for fixed-radius neighbor search, ggplot2 for diagnostic plots, and parallel for socket-based multi-core processing. Exporting to TissuePlex additionally requires arrow. The package is available on GitHub and archived at Zenodo [41] under the GNU Affero General Public License v3.0, and a commercial license is available on request. The version described in this article is 1.0.0.

### NICHESObject data model and inputs

The central data structure of NICHESv2 is the NICHESObject, a 15-slot S3 class that organizes LR communication data across four levels (Fig. 1). The cell level ($cell.list, $cell.data, $cell.meta) records per-cell gene expression and metadata. The edge level ($edge.list, $edge.data, $edge.meta) stores every edge, which is identified by the canonical string “SendingCell|ReceivingCell”, and non-zero pairwise LR scores for the edge. The neighborhood level ($neighborhood.cell.list, $neighborhood.edge.list, $neighborhood.meta) organizes each cell’s local neighborhood context. The fourth level ($gene.list, $gene.meta, $LRM.list, $LRM.meta) tracks the genes and LRMs. Two remaining slots hold optional segmentation polygons and an $aggregations list populated on demand by downstream analysis functions.

We built the core data model on a sparse long-format data table. Rather than materializing a dense edge-LRM score matrix, which scales as O(NL) with edge count N and LR pair count L, NICHESv2 stores only non-zero scores. The primary data tables, $edge.data and $cell.data, are keyed data.table objects in long format: one row per (edge, LRM) or (cell, gene) pair respectively. This representation scales with observed interaction density, making analysis of tissue atlas-scale datasets computationally tractable. We implement the NICHESObject as a plain S3 list, ensuring compatibility with standard R workflows without dependency on any external object framework. Object-level attributes, set at construction and carried downstream, record mode (“spatial” or “nonspatial”) and, when supplied, sample.col, the metadata column used for partitioning.

Beyond the core data model, NICHESv2 accepts data from any common single-cell framework. Expression can be supplied as a raw sparse matrix, a Seurat V4 or V5 object, or an AnnData (.h5ad) file read directly through rhdf5 without a Python installation. LR pairs are drawn from load_LRM_database(), which offers ConnectomeDB2025 [42] as the default and FANTOM5 [43], both bundled offline for human, mouse, rat, and pig; OmniPath [44] through dynamic query; or any user-supplied data frame. LR tables for other species can be supplied in the same way, for example the ten further species tables that ConnectomeDB2025 provides.

### Edge list construction

Before building an object, users can choose the radius with Explore_Radius_Neighborhood(), which estimates the mean, median and standard deviation of the number of neighbors per cell over a range of radii, from a random sample of cells (2,000 by default). It runs a single fixed-radius search (dbscan::frNN) at the largest radius and evaluates smaller radii by thresholding the returned distances, so the search tree is built only once. In spatial mode, NICHESv2 supports two neighborhood definitions. For kNN neighborhoods, RANN::nn2 is called with the x/y coordinates from cell metadata to retrieve the k nearest neighbors of each cell by Euclidean distance; only mutual edges, where both cells appear in each other’s neighbor lists, are retained, ensuring a symmetric undirected graph. For fixed-radius neighborhoods, dbscan::frNN identifies all cells within a user-specified radius r in the same coordinate units; this search is inherently symmetric. In both cases, autocrine self-loop edges are appended for every cell after neighbor edge construction. In non-spatial mode, edges are drawn by type-stratified random sampling within each cell-type stratum using a fixed seed (default 42) for reproducibility; an optional per-stratum edge cap (max.cells) limits computation for heavily populated type combinations. When a sample column is specified via sample.col, the full edge construction pipeline runs independently within each sample partition and the resulting per-sample objects are merged via merge_NICHESObjects(), preventing edges from crossing biological samples. Merging is a linear-time row append; barcodes must be unique across samples, and NICHESv2 stops with an error if any barcode appears in more than one sample.

### LR scoring

For each directed edge, NICHESv2 scores all LR pairs present in the supplied database. With the product scoring function, the score for a given LR pair is the product of the sending cell’s ligand expression and the receiving cell’s receptor expression. With the minimum scoring function, the score is the elementwise minimum of the two values. Both scoring functions extend naturally to multi-gene complexes: ligand or receptor symbols joined by underscores (e.g., COL1A1_COL1A2) are split into component genes, each component is looked up in the count matrix, and the product or minimum is taken across all components before the inter-partner operation is applied, ensuring that a zero-expressed component correctly yields a zero complex score with either scoring function. Raw scores are stored in the score column of $edge.data. A separate column, score.norm, holds an edge-internal normalization in which each edge’s LRM score vector is rescaled to sum to one across all LRM pairs (controlled by normalize.method, default “prop”). This per-edge proportion is distinct from the choice of input expression matrix (raw or log-normalized), which is set upstream by the extracted expression layer, not by normalize.method.

### Neighborhood aggregation framework

Neighborhood-level aggregation is performed by aggregate_NICHESObject(), which calls add_neighborhood_edge_agg() internally. For each focal cell, edges in its neighborhood are classified into five directional categories: in (neighbor to focal cell), out (focal cell to neighbor), cross (neighbor to neighbor, neither endpoint is the focal cell), self.autocrine (focal cell to focal cell), and other.autocrine (neighbor-to-neighbor autocrine). Three summary metrics are computed per focal cell per LRM pair within each category: sum (total signal across all edges in the category), mean (sum divided by total edge count), and cmean (sum divided by the count of non-zero edges; NA when no edges carry signal). An in/out ratio is additionally computed per focal cell per LRM pair. Computationally, aggregation is implemented via sparse matrix multiplication: five binary indicator matrices A (cells x edges) encoding category membership are constructed once; the score matrix B (edges x LRM pairs) is then multiplied in chunks of chunk.size LRM pairs (default 50) to bound peak memory. Results are stored in $aggregations$neighborhood.edge.agg as a keyed data.table with one row per focal cell x LRM pair combination.

### Interactive visualization with TissuePlex

export_to_TissuePlex() converts a NICHESObject’s edge data to a platform-agnostic edges.parquet file with one row per directed edge and ligand-receptor pair, carrying cell centroids, scores, and optional cell-type labels. Placed alongside a Xenium, Visium, Visium HD, MERSCOPE, or CosMx output directory, this file is rendered by TissuePlex, a web-based viewer that overlays the communication graph on the platform’s morphology image as WebGL vector lines. Directed edges are drawn with arrowheads and autocrine edges as rings, any subset of ligand-receptor pairs can be toggled interactively, edges can be colored by score or by sending or receiving cell type, and a split-screen mode enables synchronized comparison of two regions or timepoints. TissuePlex is launched through Docker and requires no further configuration. TissuePlex (version 1.0.2), like NICHESv2, is available under the GNU Affero General Public License v3.0.

### PPLR dataset and analysis parameters

The post-pneumonectomy lung regeneration (PPLR) dataset [25] comprises 330,317 cells profiled by Xenium spatial transcriptomics across 24 tissue sections from Rattus norvegicus. Sections were collected at four timepoints: Homeostasis (Day 0), Inflammation (Day 3), Regeneration (Day 7), and Maturation (Day 14), with three biological replicates per timepoint, from two anatomical regions (adventitial and subpleural). NICHESv2 was run with mode = “spatial”, rad = 25 (µm), the ConnectomeDB2025 LR database for rat, and default raw-count product scoring (expression extracted with layer = “counts” and method = “product”). Sample splitting was applied via sample.col to prevent cross-section edges. Neighborhood aggregation was performed with default parameters (chunk.size = 50).

### Benchmarking

We benchmarked NICHESv2 against NICHESv1 on the pairwise LR scoring task shared by both tools. To vary dataset size we cropped square bounding boxes of half-width 100, 150, 200, 300, 400, 500, and 600 µm around each tissue microarray (TMA) centroid in the PPLR atlas and combined all 24 per-TMA crops into a single Seurat object, giving total cell counts of 5,065 to 158,690. Because inter-TMA spacing greatly exceeds the 25 µm neighborhood radius, no cross-TMA edges form, so running on the combined object is equivalent to processing each TMA independently.

We ran NICHESv2 through create_NICHESObject() with mode = “spatial”, rad = 25, the FANTOM5 database for rat, and n.cores swept over 1, 2, and 4. We ran NICHESv1 through RunNICHES() with CellToCellSpatial = TRUE and all other output modes (CellToNeighborhood, NeighborhoodToCell, CellToCell, SystemToCell, CellToSystem) set to FALSE, so that both tools computed the same quantity: directed pairwise LR scores for every spatial neighbor pair within 25 µm. We used FANTOM5 here because it is the LR database bundled with both versions, so both scored the same fixed set of pairs. The biological analyses (Figs 3–6) use ConnectomeDB2025. NICHESv1 could not be benchmarked beyond the 600 µm crop (158,690 cells) because it exhausted the memory of the node.

We recorded wall-clock runtime with proc.time() and peak memory as the sum of the max-used Ncells and Vcells columns returned by gc() immediately after each run, which reflects peak R heap allocation during that call. Peak memory was compared at n.cores = 1, because gc() reports only the main R session. With n.cores > 1, scoring runs in separate worker processes, each holding its own copy of the expression matrix and edge list, so total memory grows with the number of cores. All benchmarks ran on a single node of the Yale McCleary HPC cluster (Intel Xeon Platinum 8358 @ 2.60 GHz, 2 × 32 cores, ∼1 TB RAM; Yale Center for Research Computing) with 16 cores allocated via SLURM. The benchmark was run in R 4.4.1 with NICHESv2 0.0.9000, the development version available at the time, and NICHES 1.2.4 (NICHESv1). All other analyses used NICHESv2 1.0.0.

To project scaling beyond the measured range we fit power laws by ordinary least squares on log-transformed runtime and peak memory against log cell count, using all seven measured sizes for each tool and core count, and evaluated the fits at the full PPLR atlas size of 330,317 cells. Runtime fits were strong (R² ≥ 0.99). Memory fits were weaker (R² 0.89 to 0.92) because baseline R heap allocation dominates the smallest crops and flattens the low end of the curve; fitting only the four largest sizes yields steeper memory scaling for NICHESv1 (n^1.65, projecting above 2 TB) and for single-core NICHESv2 (n^0.74, projecting 138 GB). The all-seven fit is conservative for NICHESv1 but favorable to NICHESv2, so we report it for both tools together with the four-largest fit for NICHESv2.

### Scoring-setting comparison

To compare scoring settings, NICHESv2 was run four times on the full PPLR atlas using create_NICHESObject() with mode = “spatial”, rad = 25 (µm), the ConnectomeDB2025 LR database for rat, sample.col = “TMA”, and cell.type.col = “Type.6”, varying only the input expression matrix (raw counts or the Seurat data layer, log-normalized by LogNormalize with a scale factor of 10,000, via extract_NICHESInputs_Seurat() with layer = “counts” or “data”) and the scoring function (product or minimum).

Comparisons used a fixed random sample of 150,000 edges, scored under all four settings. Statistics computed within an LRM were restricted to the 506 of 558 LRMs with at least 200 sampled edges. Two *Cxcl1* LRMs are listed twice in the rat LR database, so each (edge, LRM) pair was counted once. Within each LRM, each edge’s score under each setting was also expressed as its percentile among that LRM’s edges, so that edges could be ranked by score on a common scale across LRMs.

Exemplar LRMs for Fig. 3C were selected by the Spearman correlation between raw-product and normalized-product scores across each LRM’s edges, computed first on the atlas-wide edge sample and, for candidates with insufficient signal in the exemplar section (PNX7_F1_Ad), recomputed on edges with both endpoints in that section. LRMs with fewer than 20,000 such edges were excluded (66 of 558 remained), and two LRMs among those with the lowest correlation were rendered. Within PNX7_F1_Ad, three spatially separate tissue regions were identified by k-means clustering (k = 3) of cell centroid coordinates. For each region we recorded the number of cells, mean transcript count (nCount) and most common cell type (Type.6), and compared total raw and normalized scores for each LRM over edges with both endpoints in the region. The region emphasized under raw scoring had the highest mean transcript count (196 per cell; most common cell type ATII) and the region emphasized under normalized scoring the lowest (97 per cell; transitional macrophages; Additional file 1: Fig. S1).

Agreement between two settings was measured at two levels. At the LRM level, it was the Spearman correlation, across all 558 LRMs, of each LRM’s total score over all edges in the atlas; this was at least 0.98 for every pair of settings. At the edge level, it was the Spearman correlation of the two settings’ scores across each LRM’s edges, summarized as the median across LRMs: 0.47 between raw-product and normalized-product scoring, 0.34 between the two minimum settings, 0.87 between normalized-product and normalized-minimum scoring, and 0.55 between the two raw settings (Fig. 3D).

The variance in each setting associated with transcript count was estimated on the same edges and LRMs (Additional file 1: Fig. S2). Edge count depth and feature depth were the geometric means of the two endpoint cells’ total transcript counts (nCount) and detected genes (nFeature). Within each LRM, the score percentile was regressed on natural cubic splines (4 degrees of freedom) of log10 count depth, log10 feature depth, or both, and the variance explained was partitioned into components unique to each measure and shared between them, then averaged across LRMs. Depth was associated with 51% and 47% of the variance under normalized-product and normalized-minimum scoring (median Spearman ρ with count depth = −0.70 and −0.68, negative in all 506 LRMs) and with 9% and 4% under raw-product and raw-minimum scoring (ρ = 0.24 and 0.14). Count and feature depth were highly correlated across cells (r = 0.97 on a log scale), and most of the explained variance was shared between them. Only nonzero scores are stored, and a score is zero under all four settings exactly when the ligand or receptor is undetected, so this analysis compares the settings on detected interactions.

For Fig. 3E (left and middle), all edges sent by activated mesothelium or by transitional macrophages were scored under the raw-product and normalized-product settings, and each score was expressed as the base-2 logarithm of its ratio to that LRM’s median score over all edges in the atlas under the same setting. For each sending cell type, receiving cell types with at least 1,000 edges were ranked by the difference between their median normalized and median raw values, and the three with the largest and the three with the smallest differences were shown; doublet and low-count classes were excluded.

For Fig. 3E (right), edges were grouped by the cell types of their sending and receiving cells (Vector Types). For each of the 470 Vector Types with at least 1,000 sampled edges, we computed the fraction of its edges whose percentile within their LRM was higher under raw-product than under normalized-product scoring, and the mean, over its edges, of the geometric-mean transcript count of each edge’s two cells. To test whether cell type affected this beyond transcript count, each edge’s transcript count was divided by the median transcript count of its Vector Type, and the fraction of edges ranked higher under raw-product scoring was computed in bins of this ratio, pooling the 470 Vector Types (Additional file 1: Fig. S2C). Within each Vector Type, the Spearman correlation across its edges between transcript count and the difference between the raw-product and normalized-product percentiles was also computed (Additional file 1: Fig. S2D). It was positive in all 470 Vector Types (median 0.90).

### Comparison with edge-resolution tools

NICHESv2 was compared with CytoSignal (v0.5.1), COMMOT (v0.0.3) and Scriabin (GitHub commit bce695b). Each tool received an identical, species-harmonized ligand-receptor set (the single-gene pairs scored by NICHESv2) and matched expression. For the spatial comparison, CytoSignal and COMMOT were run on PPLR section PNX7_F1_Ad with a 25 µm neighborhood: CytoSignal with a custom database built from the harmonized pairs, taking its LRscore as the per-receiver value; COMMOT with spatial_communication (dis_thr = 25 µm), taking its summed per-cell received signal and, for visualization, the communication_direction vector field. The NICHESv2 receiver score was the sum of incoming edge scores per cell and LRM. Per-LRM concordance was computed, within each LRM, as the Spearman correlation of per-cell receiver scores across cells scored by either tool, and summarized by its median over LRMs. The same comparison was also made at interaction level, by summing each tool’s per-cell scores within each LRM across the section and correlating those totals across LRMs. All three pairwise comparisons were computed identically, including CytoSignal versus COMMOT, which excludes NICHESv2 and serves as a control. For the non-spatial comparison, Scriabin’s GenerateCCIM and NICHESv2 in non-spatial mode were run on the panc8 fluidigmc1 subset [30] (638 cells) with the same pairs; cell-type communication was summarized as the total signal per sender-by-receiver cell-type pair, on log-normalized (NICHESv2) and SCTransform-normalized (Scriabin) expression.

### Neighborhood aggregation analyses

Cell-type-level communication was compared with CellChat (v2.2.0.9001) run in spatial mode, independently within each of the 24 sections, with interaction.range set to 25 µm to match the NICHESv2 neighborhood radius and 100 bootstrap permutations. CellChat was supplied with a custom database built from the same ligand-receptor set scored by NICHESv2, restricted to single-gene pairs whose ligand and receptor are both present in the Xenium panel, and was run on log-normalized counts. Communication probabilities were summed across sections for each (LRM, sending type, receiving type) triple. The matching NICHESv2 quantity was the mean edge score for that triple, so that the two tools are compared on per-pair signaling intensity rather than on the number of contributing edges. Doublet and low-count annotations were excluded throughout. Triples were retained when the CellChat probability was greater than zero and at least 10 NICHESv2 edges supported them. Sender and receiver marginals were then formed by summing each tool’s per-pair value over all partner cell types, and concordance was computed per LRM as the Spearman correlation between the two tools across cell types, for LRMs with at least five cell types on that side. This yields a median sender ρ = 0.87 across 378 LRMs and a median receiver ρ = 0.84 across 439 LRMs; the atlas total of 558 LRMs applies to the coverage analysis below, not to this comparison.

Per-cell send/receive polarity was computed for every (cell, LRM) pair with any outgoing or incoming signal as the cell’s summed outgoing edge score divided by the sum of its outgoing and incoming edge scores, so that 1 denotes a cell that only sends and 0 a cell that only receives that LRM; doublet and low-count annotations were excluded. The share of pairs with polarity exactly 0 or 1 gives the fraction of cells acting as exclusive senders or receivers of an LRM. LRMs were assigned to seven families (chemokine, cytokine, growth factor, Wnt/Hedgehog, contact/guidance, adhesion/extracellular matrix (ECM) and other) by the molecular family of the ligand (Additional file 2: Table S1), and Figure 5B (bottom) shows the mean polarity for each cell type and family. A cell type was counted as leaning toward sending or receiving in a family when this mean exceeded 0.55 or fell below 0.45.

Microenvironment coverage was computed per LRM as the fraction of all 330,317 cells receiving a non-zero neighborhood value, under directional-only aggregation (at least one incoming or outgoing edge, the slice available to NICHESv1) and under whole-neighborhood aggregation (at least one incoming, outgoing or cross-neighborhood edge). Edge-category composition was computed over all neighborhood edges in the atlas as each of the five directional categories’ share of edge count and of summed neighborhood score. The share expected from geometry alone was computed in the same way from all edges of the 25 µm radius graph of each section, whether or not they carried a score. For the maps in Fig. 5C, each cell’s score for a category is the summed score of its neighborhood edges in that category divided by the total number of edges in its neighborhood (score.*.mean in the package output), so that the five category scores add up to the cell’s total. The four maps share one logarithmic color scale whose limits are the 1st and 99th percentiles of the non-zero total scores in the section, and cells with a score of zero are shown in gray.

For the neighborhood-composition analysis, add_neighborhood_composition() gave, for each cell, the fraction of its neighbors belonging to each cell type, where the neighbors are the cells joined to it by an edge and the cell itself is counted (include.self = TRUE, the default). These fractions were averaged over the cells of each focal cell type, giving one composition matrix per timepoint with focal cell types as rows and neighbor cell types as columns. Doublet and low-count annotations were excluded from both axes, and the remaining fractions were not rescaled. Cell types were retained if they had at least 50 cells overall and were present at every timepoint, giving 44 types. Rows and columns share a single hierarchical ordering (ward.D2) of the matrix pooled over timepoints. Figure 6A shows the Day 7 minus Day 0 difference of these matrices, so that positive values mark neighbor types more common during regeneration, with the color scale capped at the 98th percentile of the absolute differences. For display, cell types with fewer than 30 cells at Day 0 or at Day 7 are not drawn, except the three transitional types, whose rarity at Day 0 is the result being shown. This leaves 38 of the 44 types, and the values shown are unchanged. Figure 6B shows the average neighbor fractions of Day-7 transitional epithelial cells for the ten most common neighbor types other than doublet and low-count annotations. A cell type’s overall abundance at a timepoint was taken as its fraction of all cells at that timepoint.

For Fig. 6C, sections PNX0_F1_Ad (Day 0) and PNX7_F1_Ad (Day 7) were rendered in TissuePlex, with segmented cells colored by cell type, *Tnc* and *Itgb6* transcripts shown, and *Tnc-Itgb6* edges colored by their raw-product score. The color scale was set to 0 to 6 in both views, so edges scoring above 6 are drawn in the top color. TissuePlex draws cells with semi-transparent fills over a black background, so the cell-type colors in Fig. 6C are darker than those in Fig. 6D. The two exports differed in pixel size, so the Day-0 image was enlarged until its 20 µm scale bar matched that of the Day-7 image, and both were cropped to the same width. For Fig. 6D, the segmented cells of four sections were drawn in one common square window, so that all four maps share one scale.

## Additional files

Additional file 1 (.docx). Supplementary Figures S1–S5. Fig. S1, the regions emphasized by raw and normalized scoring differ in transcripts per cell. Fig. S2, transcript count and edge score under each scoring setting. Fig. S3, single-cell agreement among the three spatial tools. Fig. S4, NICHESv2 and CellChat cell-type communication for five further LRMs. Fig. S5, most cells only send or only receive a given LRM.

Additional file 2 (.xlsx). Supplementary Table S1. Family assignment of the 558 LRMs scored in the PPLR atlas, by the molecular family of the ligand (Fig. 5B).

## Availability and requirements

**Project name:** NICHESv2

**Project home page:** https://github.com/RaredonLab/NICHESv2

**Archived version:** https://doi.org/10.5281/zenodo.24727934

**Operating system(s):** Platform independent

**Programming language:** R

**Other requirements:** R 4.1.0 or later (4.2 or later for the AnnData reader). The arrow package for export to TissuePlex.

**License:** GNU Affero General Public License v3.0. A commercial license is available on request.

## Abbreviations

ATII: alveolar type II
CCC: cell-to-cell communication
ECM: extracellular matrix
GEO: Gene Expression Omnibus
HPC: high-performance computing
kNN: k-nearest neighbors
LR: ligand-receptor
LRM: ligand-receptor mechanism
PPLR: post-pneumonectomy lung regeneration
scRNA: single-cell RNA sequencing
TMA: tissue microarray

## Declarations

### Ethics approval and consent to participate

Not applicable.

### Consent for publication

Not applicable.

### Availability of data and materials

**Data.** The PPLR Xenium dataset, including the annotated Seurat object analyzed here (xenium.PPLR.20260728.Robj), is available from https://doi.org/10.64898/2026.11.25.768918 [25]. The human pancreatic islet data used for the comparison with Scriabin are the Fluidigm C1 subset of Gene Expression Omnibus (GEO) accession GSE86469 [30] (https://www.ncbi.nlm.nih.gov/geo/query/acc.cgi?acc=GSE86469), accessed through the R package panc8.SeuratData (version 3.0.2).

**Code.** NICHESv2 and TissuePlex are released under the GNU Affero General Public License v3.0.

**NICHESv2 (version 1.0.0):** https://github.com/RaredonLab/NICHESv2, archived at Zenodo (https://doi.org/10.5281/zenodo.24727934). A commercial license is available on request.

**TissuePlex (version 1.0.2):** https://github.com/RaredonLab/TissuePlex, archived at Zenodo (https://doi.org/10.5281/zenodo.24728403).

**Analysis code for this article:** https://github.com/RaredonLab/nichesv2-paper. It regenerates every figure, table and reported value from the public data above.

### Authors’ contributions

Contributions are listed using the CRediT taxonomy.

**N.W.:** Conceptualization, Methodology, Software, Validation, Formal analysis, Visualization, Writing – original draft, Writing – review & editing

**D.S.P.A.:** Methodology, Investigation, Data curation, Writing – review & editing

**S.E.E.:** Conceptualization, Data curation, Writing – review & editing

**W.D.:** Methodology, Software

**K.H.L.:** Methodology, Validation, Writing – review & editing

**M.T.G.:** Investigation, Resources

**N.K.:** Methodology, Validation, Writing – review & editing

**S.B.:** Methodology

**A.O.-Z.:** Methodology, Writing – review & editing

**C.K.:** Conceptualization, Writing – review & editing

**M.S.B.R.:** Conceptualization, Methodology, Software, Supervision, Project administration, Funding acquisition, Writing – review & editing

All authors read and approved the final manuscript.

## Supporting information

Additional F ile 2: Table S1

## Acknowledgements

We thank Jing Yan (Department of Molecular, Cellular and Developmental Biology, Yale University) for proofreading and feedback on initial drafts of the manuscript, and the laboratories of Alicia Little (Department of Dermatology, Yale School of Medicine) and Jaymin Kathiriya (Icahn School of Medicine at Mount Sinai) for beta testing NICHESv2. We thank the Yale Center for Research Computing for use of the McCleary high-performance computing cluster.

## Use of generative AI

We used Claude (Anthropic), an AI assistant, between March and November 2026, through the Claude chat application and Claude Code, using the models Claude Sonnet 4.6, Claude Opus 4.8, Claude Sonnet 5, Claude Opus 5 and Claude Opus 5.5. Claude helped write the code, tests and documentation of the NICHESv2 R package to the authors’ design, wrote and ran the analysis and plotting scripts for Figures 2 to 6 and the supplementary materials to the authors’ specifications, and helped draft and revise the manuscript text, including checking each reported value against the data and code.

The concept and design of NICHESv2, the study design and data, the choice of analyses and parameters, and the interpretation of the results are the authors’ own. The authors reviewed every change before accepting it, tested the package code before committing it and reran the analyses for Figures 3 to 6 from the public data to confirm the reported values. They take full responsibility for the content of this article. No figure content was produced by generative image models.

