## Supplemental Data 1 for "NICHESv2: edge-level ligand-receptor communication analysis with deterministic scoring and flexible neighborhood aggregation"

### Additional file 1

Supplementary Figures S1–S5

#### Supplementary Figure S1. The regions emphasized by raw and normalized scoring differ in transcripts per cell.

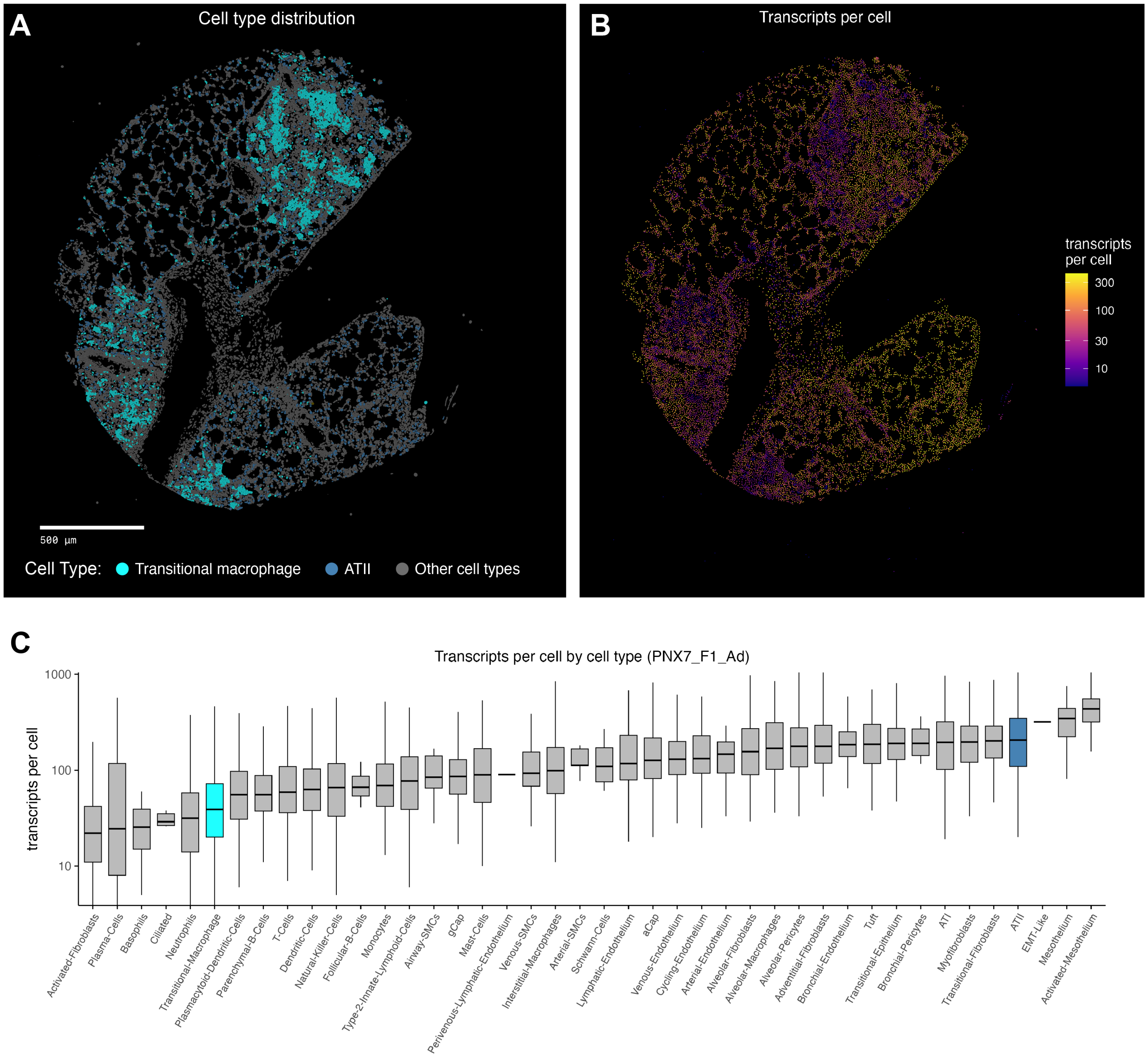


Section PNX7_F1_Ad, as in Fig. 3C. (A) Cell types rendered in situ with TissuePlex: transitional macrophages (cyan), ATII cells (blue) and all other cell types (gray). Scale bar, 500 µm. (B) The same section, with each cell colored by its total transcript count (log scale; colors span the 5th to 95th percentile of cells, and cells outside that range take the end colors). The section divides into three spatially separate regions (Methods). The left region, emphasized under normalized scoring in Fig. 3C, has a mean of 97 transcripts per cell, and its most common cell type is transitional macrophages. The lower-right region, emphasized under raw scoring, has a mean of 196, and its most common cell type is ATII. The largest region, at the top, has a mean of 123. (C) Transcripts per cell for each cell type in the section, ordered by median, with transitional macrophages (cyan) and ATII cells (blue) highlighted. Boxes show the median and interquartile range; whiskers extend to 1.5 times the interquartile range. Doublet and low-count classes are excluded.

### Supplementary Figure S2. Transcript count and edge score under each scoring setting.

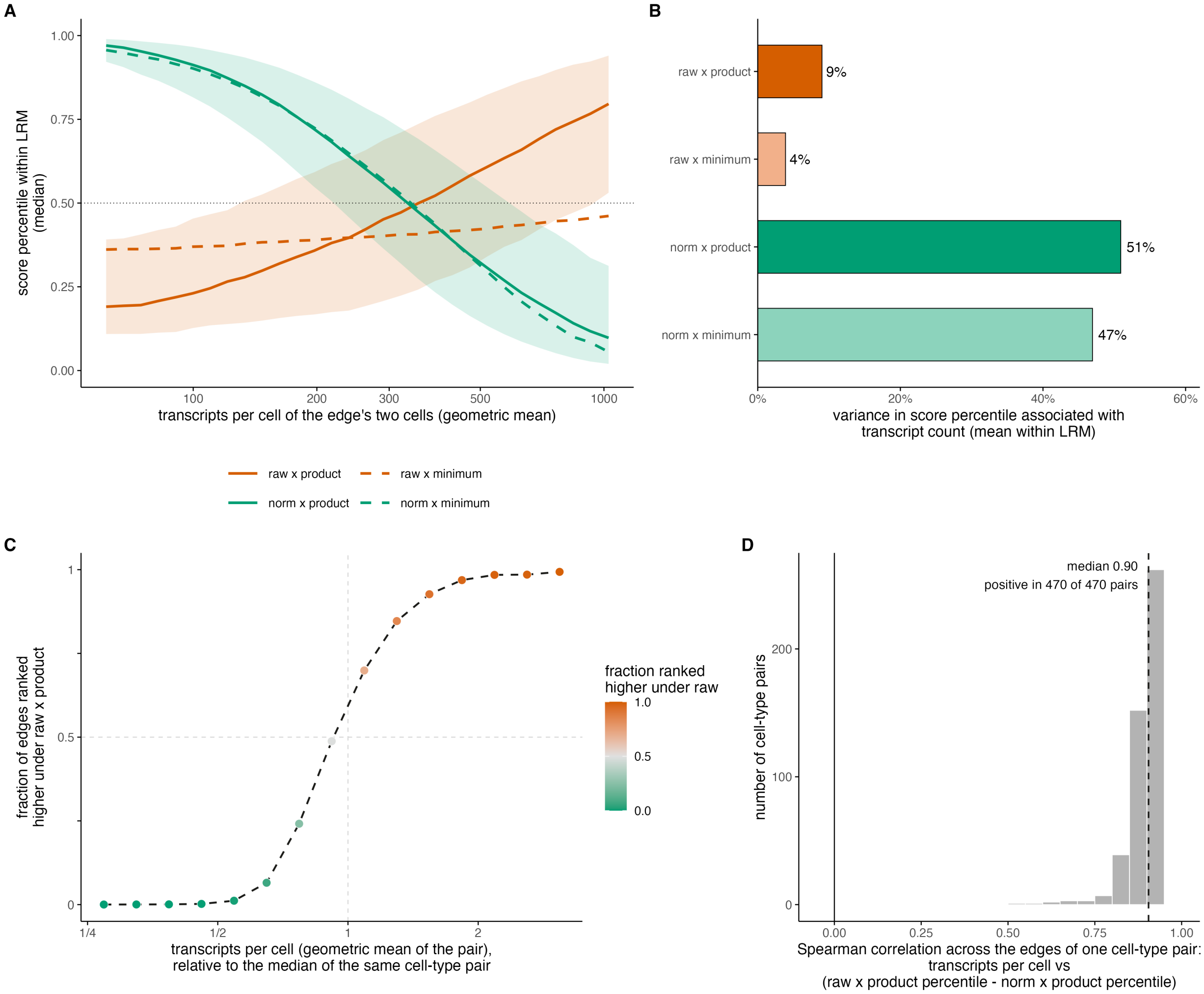


The 506 LRMs with at least 200 edges in the fixed 150,000-edge sample, 4.3 million (edge, LRM) pairs in total (Methods). Each edge's score is expressed as its percentile among the edges of its LRM, and its transcript count as the geometric mean of the total transcript counts of its two cells. (A) Median score percentile against transcript count (log scale, 30 bins), under raw (vermillion) and normalized (green) scoring, with the product (solid) and minimum (dashed) scoring functions. Shading shows the interquartile range for the two product settings; the dotted line marks the 50th percentile. (B) Share of the variance in score percentile associated with transcript count, estimated by spline regression within each LRM and averaged across LRMs (Methods). Transcript count and the number of detected genes per cell were highly correlated across cells ($r = 0.97$ on a log scale), so (B) shows the two together; detected genes alone added about 1%. A median that changes markedly with transcript count, as for raw-product scoring in (A), can still correspond to a small share of variance in (B) when individual edges are widely spread around that median, as the shading shows. (C) Edges ranked higher under raw

scoring within cell-type pairs, drawn as in Fig. 3E (right) but with cell type held fixed. Each edge’s transcript count (geometric mean of its two cells) is expressed relative to the median of its sender-receiver cell-type pair (Vector Type), so that 1 marks the median edge of that pair. Edges of the 470 Vector Types with at least 1,000 edges are pooled and binned by this relative count. Each dot is one bin, positioned by its relative transcript count (x) and the fraction of its edges ranked higher under raw than under normalized scoring (y). Color encodes the same fraction, and the dashed line connects the bins. (D) Transcript count and raw-versus-normalized ranking within each cell-type pair. For each of the 470 Vector Types, the Spearman correlation across its edges between transcript count and the difference between the edge’s percentiles under raw-product and normalized-product scoring (percentiles within LRM, as in Fig. 3D). Positive values mean that edges with more transcripts were ranked higher under raw relative to normalized scoring. Dashed line, median.

### Supplementary Figure S3. Single-cell agreement among the three spatial tools.

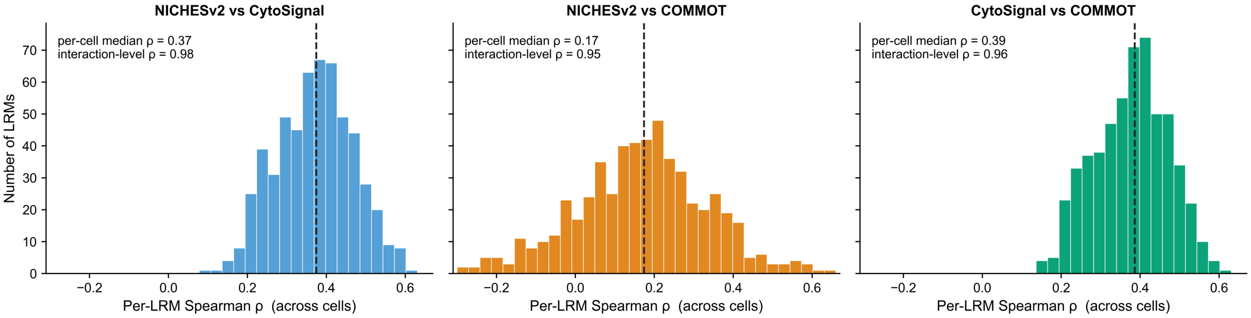


Section PNX7_F1_Ad, as in Fig. 4A. For each LRM, the per-cell receiver scores of two tools were compared by Spearman correlation across the cells scored by either tool, giving one correlation per LRM (Methods). Histograms show the distribution of these correlations over LRMs for NICHESv2 versus CytoSignal (left), NICHESv2 versus COMMOT (center) and CytoSignal versus COMMOT (right), with the median marked by a dashed line. The comparison between CytoSignal and COMMOT excludes NICHESv2 and serves as a control. Each panel also gives the interaction-level correlation, computed across LRMs on each tool's per-LRM total score over the section (Methods). All panels share bins and axes.

### Supplementary Figure S4. NICHESv2 and CellChat cell-type communication for five further LRMs.

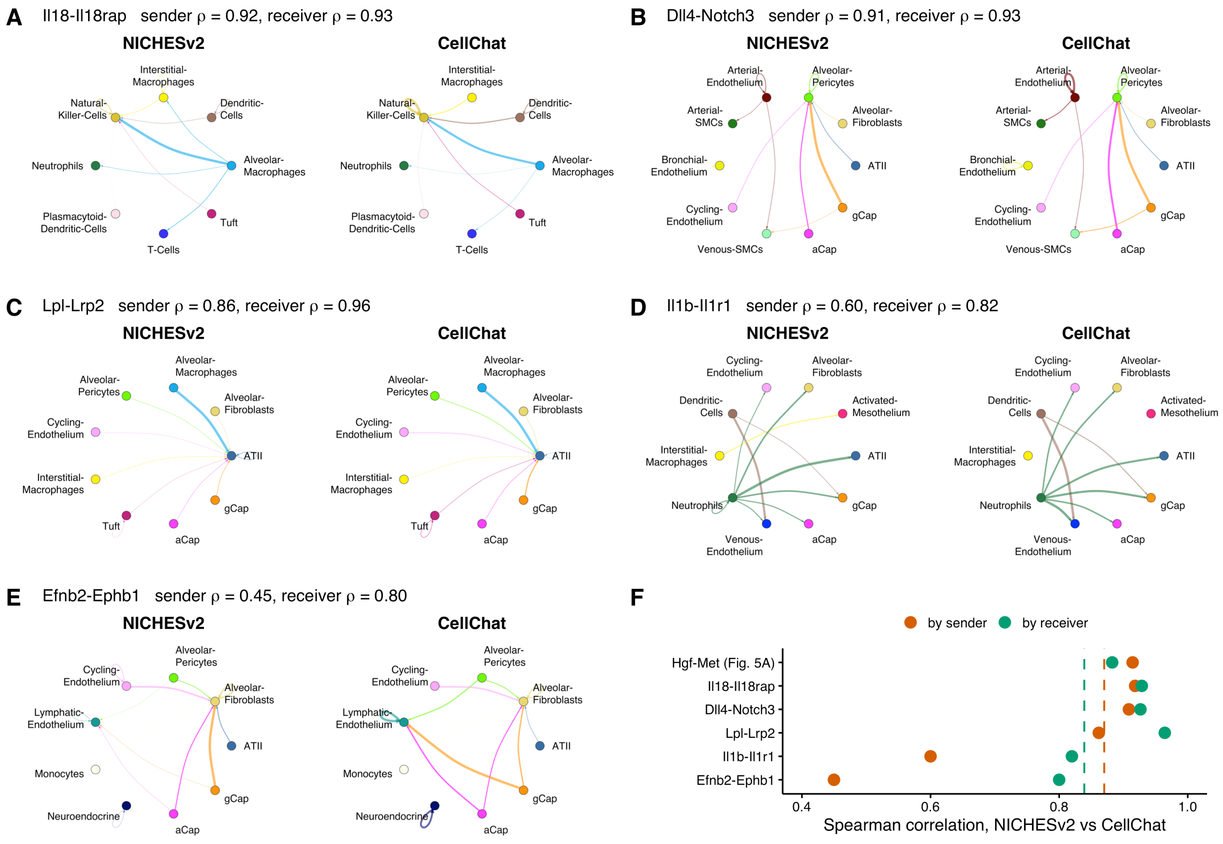



The five LRMs were chosen to span high to low agreement between the two tools, and are ordered from highest (A) to lowest (E) agreement by sender. (A–E) For each LRM, the strongest cell-type channels in NICHESv2 (left) and CellChat (right), drawn as in Fig. 5A. Each network shows the eight strongest channels of each tool and the cell types they connect, with arrows pointing from sending to receiving cell type and edge width scaled to the strongest channel of that tool. Doublet and low-count cell types are excluded. The correlations above each panel are the Spearman correlations between the two tools across cell types, for each cell type's strength as a sender (sender $\rho$) and as a receiver (receiver $\rho$), as in the Fig. 5A histogram (Methods). (F) The same correlations for these five LRMs and for *Hgf-Met* (Fig. 5A). Dashed lines mark the medians across all LRMs, 0.87 by sender and 0.84 by receiver.

### Supplementary Figure S5. Most cells only send or only receive a given LRM.

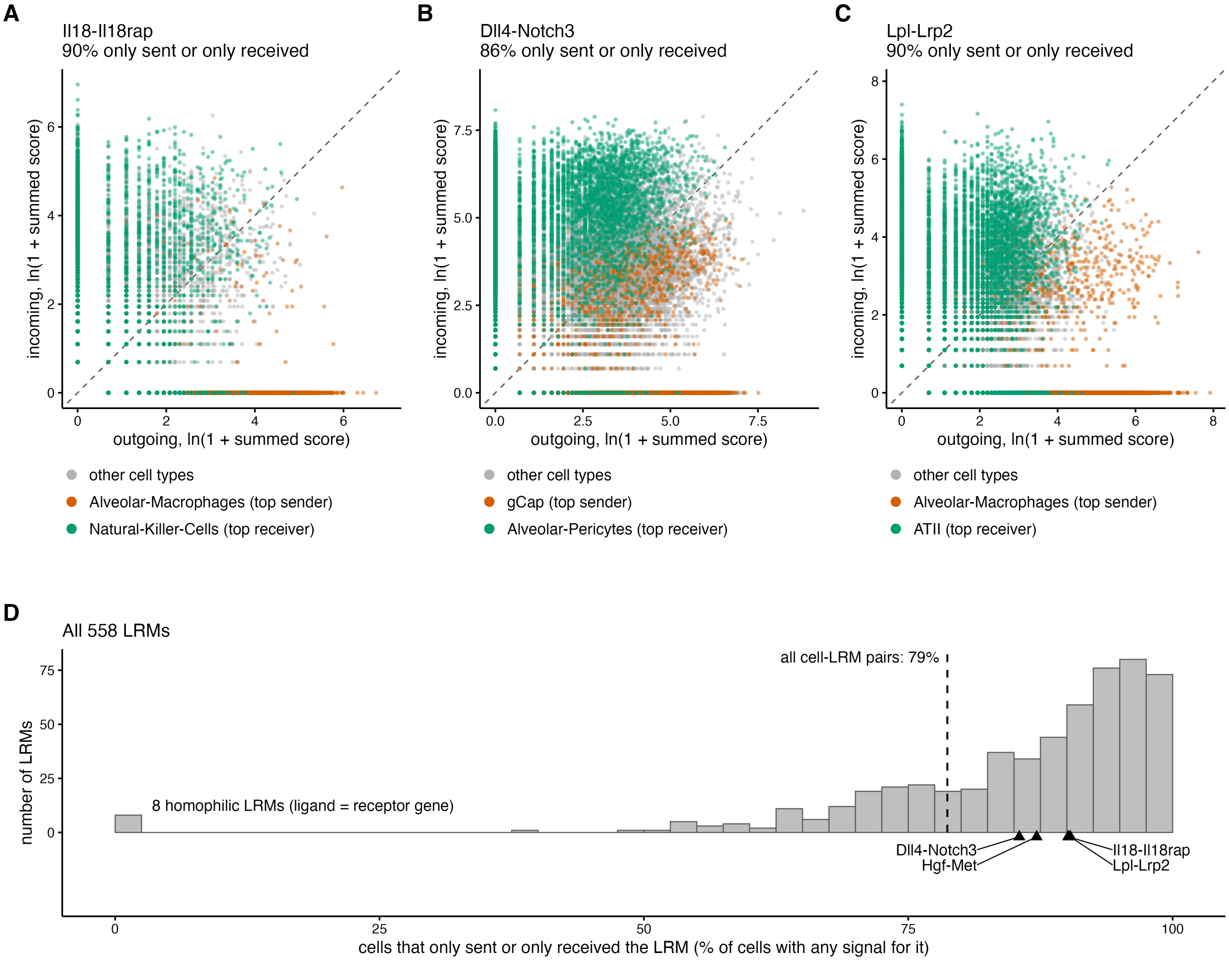



(A–C) Outgoing versus incoming score of each cell with any signal for *Il18-Il18rap* (A), *Dll4-Notch3* (B) and *Lpl-Lrp2* (C), drawn as in Fig. 5B (top). Each point is one cell, placed by ln(1 + summed score) of its outgoing (x) and incoming (y) edges. The cell type that sends the most signal for that LRM is shown in orange, the cell type that receives the most in green, and all others in gray. Cells on the x-axis only sent and cells on the y-axis only received. The share of cells that only sent or only received is given above each panel. (D) The same share for each of the 558 LRMs. The dashed line marks the value over all cell-LRM pairs in the atlas (79%), and triangles mark *Hgf-Met* (Fig. 5B) and the LRMs in A–C. The bar at 0% holds the eight homophilic LRMs, whose ligand and receptor are the same gene, so that every cell that sends also receives. Doublet and low-count cell types are excluded.
